# A Long Covid subtype characterized by monocyte dysfunction and systemic glucocorticoid resistance as a unifying disease mechanism

**DOI:** 10.64898/2026.12.06.771705

**Authors:** Reinier Raymakers, Bart Humer, Julia Berentschot, Merel Hellemons, Freek van Hemert, Paul van Swinderen, Willem A Dik, Anja van de Stolpe

## Abstract

**Introduction:** Detailed understanding of the mechanism behind immune cell dysfunction in Long Covid (LC) patients and identification of drug targets is necessary for development of diagnostics and therapy. Cellular Signal Transduction Pathways (STP) determine the function of cells, including immune cells, and STP activity is abnormal in disease. To elucidate the pathophysiology of LC, activity of Signal Transduction Pathways (STPs) and the p53 was measured in isolated immune cell types (Monocytes, Natural Killer cells, B-cells and CD4+ and CD8+ T-cells) of 25 Long Covid patients and 25 control subjects, complemented by serum cortisol concentration.

**Methods:** Validated STAP-STP (Simultaneous Transcriptome-based Activity Profiling of Signal Transduction Pathways) software was used to quantify activity of 20 STPs and the p53 transcription factor in individual immune cell samples using transcriptome data. In addition, transcriptome data of publicly available studies (GEO database) were STAP-STP analyzed to provide contextual information on changes in monocyte STP activity caused by *in vitro* and *in vivo* (e.g. SARS-CoV-2) viral infection and auto-immune diseases.

**Results:** Results provide evidence for a glucocorticoid-resistant LC subtype, termed Virally-Induced Cortisol Resistant (VINCORE), suggestive of viral latency and characterized by increased Cortisol/GR STP activity ratio, decreased activity of the Glucocorticoid Receptor STP, Vitamin D Receptor STP and JAK-STAT1/2 STP and of the p53 activity in monocytes, in combination with elevated serum cortisol. A newly developed STAP-STP-based test diagnosed this subtype in 16-28% of study-patients, depending on stringency of diagnostic criteria (p53 activity and Cortisol/GR STP activity ratio >2 SD or > 1SD outside the normal range). *In vitro* acute infection of monocytes with pathogenic avian influenza viruses resulted in decreased p53 and VDR STP activity, while this was not found in auto-immune diseases (SLE and Rheumatoid arthritis). Thus, the abnormal monocyte phenotype in VINCORE LC patients is likely virus-induced. During follow-up of acute Covid 19 reduced p53 and VDR STP activity were temporarily present. Decreased activity of GR STP and VDR STP, and of p53 was found in monocytes of patients with a Diabetes type 1 subtype, likely induced by prior viral infection.

**Conclusion:** Monocytes from one third of LC patients (VINCORE subtype) showed a dysfunctional glucocorticoid-resistant phenotype indicative of viral latency and impaired antiviral function. Latent SARS-CoV-2 infection is proposed as a unifying pathogenic LC mechanism, causing monocyte dysfunction and a systemic neuroendocrine disorder characterized by acquired glucocorticoid resistance and HPA axis dysfunction. This disease mechanism may play a more general role in post-infectious syndromes. Results provide biomarkers/molecular drug targets for therapy development and clinical patient monitoring, and a prototype STAP-STP-based diagnostic test for LC subtyping and diagnosis of glucocorticoid resistance in general.

## Introduction

Long Covid (LC) or PASC (Post-Acute Sequelae of SARS-CoV-2) is a chronic disease caused by infection with the SARS-CoV-2 virus^1,2^, currently without a reliable diagnostic test and effective therapy. Long Covid affects at least 10% of patients acutely infected with the SARS-CoV-2 virus and is associated with debilitating symptoms that persist for an extended time period and overlap with Myalgic Encephalomyelitis/Chronic Fatigue Syndrome (ME-CFS)^3,4,5,6,7^. LC typically arises in a subset of patients several months after the acute SARS-COV-2 infection. The symptomatology is diverse. Prominent symptoms are extreme fatigue, post-exertional malaise (PEM), brain fog, depression and anxiety, disturbed circadian rhythm, and Postural Orthostatic Tachycardia Syndrome (POTS). A few subtypes can be partly distinguished by symptomatology, e.g. Mast Cell Activation Syndrome (MCAS) and Chronic Fatigue Syndrome (CFS), with or without brain fog. While some patients improve with time, a subset of patients do not improve and can be progressively handicapped by the disease. While patients with the MCAS subtype can be treated to some extent with antihistamine drugs, no effective treatment is available for the CFS subtype. Long Covid-like syndromes, especially CFS, also occur after other acute viral or bacterial infections, among which Q-fever, influenza, and sepsis, collectively called Post-Acute Infection Syndromes (PAIS)^8^. Long Covid symptomatology partly overlaps with many other diseases, such as certain psychiatric (e.g. burn-out) and auto-immune diseases.

Several LC causes have been proposed, among which latent infection with SARS-CoV-2, dysregulated immune response, especially monocyte dysfunction, vascular damage due to microclots in the circulation, and disturbed endocrinology associated with Hypothalamic-Pituitary Adrenal (HPA) axis dysfunction^2,4,5,9,10,11,12^. However, the underlying molecular disease mechanism has remained a puzzle. Lack of detailed understanding of the pathophysiology underlying the disease presents a large hurdle for development of accurate diagnostic tests and effective therapy. This study focused on improving such understanding and identification of diagnostic biomarkers and drug target(s) for rational development of (drug-based) therapies.

Normal functioning of immune cells is controlled by integrated activity of a number of important Signal Transduction Pathways (STPs)^13^. Identification of abnormal STP activity in immune cells of patients provides insight in disease pathophysiology^13^.

STAP-STP technology (Figure 1, Supplemental Figure S1) consists of Bayesian probabilistic computational modeling software to measure activity of STPs on individual cell samples, based on analysis of pre-defined transcriptome information ^14,15,16,17,18,19,20^. For each STP a mathematical model, calibrated using machine-learning (Artificial Intelligence), uses mRNA concentrations of target genes of the STP-associated transcription factor to calculate a quantitative STP activity score. For each individually analyzed sample, this results in a series of numerical activity scores for the Estrogen Receptor (ER), Androgen Receptor (AR), Progesterone Receptor (PR), Glucocorticoid Receptor (GR), Vitamin D Receptor (VDR), Retinoic Acid Receptor (RAR), Peroxisome Proliferator-Activated Receptor Gamma (PPARG), Aryl Hydrocarbon Receptor (AHR), Phospho-inositide 3-Kinase (PI3K), Mitogen-Activated Protein Kinase (MAPK), Signal Transducer and Activator of Transcription 3 (STAT3), Transforming Growth Factor-Beta (TGFB), Notch, WNT, Hedgehog (HH), Signal Transducers and Activators of Transcription 1 en 2 (JAK-STAT1/2), and Nuclear Factor Kappa-light-chain-enhancer of activated B cell (NFKB) STPs, and the p53 transcription factor. STAP-STP has been extensively validated, including for measuring the functional state of immune cells^13,19,21^.

**Figure 1.**
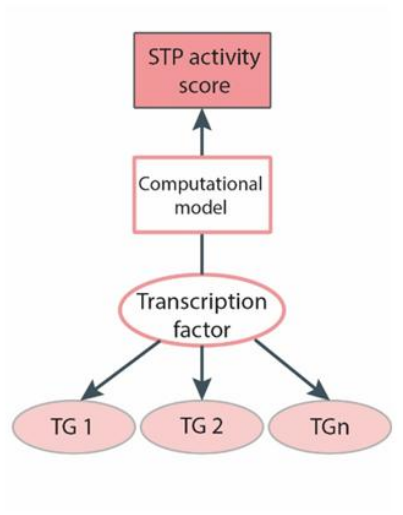
Computational model for STPs^14^. Bayesian network-based probabilistic computational model calculates STP or P53 activity from mRNA levels of a defined set of high evidence target genes of the STP-associated transcription factor. STP activity score is on a normalized 0-100 scale.

In a Long Covid Clinical Study (LC-CS), STAP-STP was used to quantitatively measure activity of clinically relevant STPs in monocytes, NK cells, B- and T-cells from Long Covid (LC) patients and from controls (C). Controls had recovered from acute Covid-19 infection without developing LC symptoms. STAP-STP analysis of publicly available transcriptome data from preclinical and clinical studies on Long Covid and other diseases provided contextual information, necessary for improved understanding of the LC pathophysiology. Together, results provide evidence for a neuroendocrinological disorder with HPA axis disturbance and glucocorticoid resistance in a subset of LC patients, caused by latent SARS-CoV infection.

Results may have broader clinical relevance, for example for post-acute-infection developed Diabetes type-1, Q-fever Fatigue Syndrome (QFS), Myalgic Encephalomyelitis/Chronic Fatigue Syndrome (ME-CFS) and other Post-Acute Infectious Syndromes (PAIS).

## Methods

### Measurement of STP activity and activity of the p53 transcription factor in immune cell samples

Development and validation of STAP-STP technology has been described in detail before^14,15,16,17,18,19,20,21,22^. The STAP-STP models for VDR and p53 have been newly developed according to the same described principle. In brief, for each STP, and similar for the p53 transcription factor, a Bayesian network-based probabilistic computational model was generated that calculates STP activity inferred from mRNA levels of a defined set of high evidence target genes of the STP-associated transcription factor (Figure 1 and Supplement 1 Figure S1). Development, calibration and validation of the VDR STP and p53 models are described in Supplement 2.

STP/P53 activity scores are presented on a normalized scale between 0 and 100 and quantitatively reflect t STP/P53 activity. Necessary target gene mRNA levels can be measured by different methods, such as microarray, RNA sequencing, and qPCR^20^. STAP-STP technology can be used to reproducibly and quantitatively analyze pathway activity in any cell type including blood cells ^13,19, 23^.

STP activity scores were measured for the hormonal pathways, Estrogen Receptor (ER), Androgen Receptor (AR), Progesterone Receptor (PR), Glucocorticoid Receptor (GR), Vitamin D Receptor, Retinoic Acid Receptor (RAR), Peroxisome Proliferator-Activated Receptor Gamma (PPARG), Aryl Hydrocarbon Receptor (AHR); growth factor pathways, Phospho-inositide 3-Kinase (PI3K), Mitogen-

Activated Protein Kinase (MAPK), Signal Transducer and Activator of Transcription 3 (STAT3); developmental pathways, Transforming Growth Factor-Beta (TGFB), Notch, WNT, Hedgehog (HH); the specific immune pathways, Signal Transducers and Activators of Transcription 1 en 2 (JAK-STAT1/2), Nuclear Factor Kappa-light-chain-enhancer of activated B cell (NFKB) and the p53 transcription factor.

#### Long Covid Clinical study (LC-CS)

25 LC patients (minimal disease duration of 12 months) and 25 patients who uneventfully and completely recovered from acute Covid-19 infection were included. Controls were matched with respect to age and gender. LC patients were selected from a large cohort available at ErasmusMC with extensive clinical annotation.

Selection criteria were (based on WHO criteria for LC): continuation or development of new symptoms 3 months after acute SARS-CoV-2 infection; symptoms lasting for at least 2 months; no other explanation for symptoms; no hospital admission for acute Covid-19 infection; no pre-existing co-morbidity; neurological / psychiatric symptoms lasting > 1 year after acute infection; Post Exertional Malaise (PEM); autonomic nervous system dysfunction; no organ damage; normal routine blood analysis. The complete annotation per patient is available in the Supplement (Supplement excel 1: Demographics LC study).

### Blood and immune cell analysis

Peripheral blood samples were obtained at the outpatient clinic at a specified timepoint. For STAP-STP analysis PBMCs were separated into immune cell subsets using FACS sorting, and RNA was isolated. Cortisol was measured in serum (total serum cortisol, nMol/L).

### Analysis of LC-CS results

For each sample STP activity scores were calculated by STAP-STP using RNAseq data (Supplement excel 1: All STP scores monocytes). In the control group normal reference ranges for each STP were established as mean +/-2 Standard Deviation (SD) (95% of C subjects) and mean +/-1 SD (68% of C subjects) of STP activity.

Individual patient STP activity scores outside a selected normal range were defined as pathological activity.

### Calculation of glucocorticoid sensitivity/resistance in monocytes

As a measure for glucocorticoid resistance in monocytes the ratio between serum cortisol and GR STP activity score was calculated for each sample to provide the Cortisol/GR ratio score. A Cortisol/GR score higher than the mean +2 SD of the control group (95% normal range) was considered as overt cortisol (glucocorticoid) resistant, higher than mean +1 SD of the control group (68% normal range) was considered as latent cortisol (glucocorticoid) resistant.

#### Transcriptome measurement

For the LC-CS, transcriptome measurement for STAP-STP analysis was performed by 3’ end RNA Quantseq Sequencing at Lexogen (https://www.lexogen.com/).

Publicly available transcriptome data downloaded from the public GEO database were Affymetrix Gene Chip® Human Genome U133 Plus 2.0 microarray data or Illumina RNA sequencing data^24^.

#### Analyzed public datasets from the GEO database

### Affymetrix microarray datasets from publicly available preclinical and clinical studies

A number of Affymetrix U133Plus2.0 microarray datasets from preclinical and clinical studies, deposited in the Gene Expression Omnibus (GEO) database, were analysed^24^. For each sample STP activity scores were calculated. Brief description of the analyzed datasets:

A. Monocytes, viral infection
  1. GSE35283^25^. Monocytes, *in vitro* infected with pathogenic viruses.
  2. GSE18791^26^ (partly described previously^13^). Monocyte-derived dendritic cells infected with NDV virus compared to mock infection, at multiple time points (1-18 hours) after infection. (B) Monocytes, auto-immune diseases
B. GSE51997^27^. Resident and inflammatory monocytes from SLE patients and healthy control subjects.
  3. GSE71370^28^. Monocytes from patients with Rheumatoid arthritis (RA) and healthy control subjects
  4. GSE93776^29^. Monocytes from patients with RA and healthy control subjects.
  5. Monocytes, post-infection syndrome
  6. GSE232310^30^. Monocytes from recent onset Type 1 diabetes (ROT1D) patients, healthy siblings, and healthy unrelated control subjects.

### High Throughput RNAseq dataset

GSE198256^31^. Monocytes from acute and reconvalescent Covid-19 patients.

#### Statistics

T-tests (unpaired, two-sided, unequal variance) were standard performed in group-wise comparisons. Other used statistical tests are indicated in the figure legend.

#### Privacy

Data from the LC-CS study and publicly available GEO transcriptome data were used in agreement with GDPR regulations.

#### RNA sequencing to detect SARS-CoV-2 mRNA

A data processing workflow was developed to detect (polyA) SARS-CoV-2 mRNAs, suitable for Quantseq 3’ end sequencing data and standard high throughput Illumina RNAseq data. A public dataset (GSE148729) containing Illumina RNAseq data from a human cell line infected with SARS-CoV-2 was used to validate the workflow (Supplement 1 Table S1).

## Results

Long Covid (LC) is a clinically heterogenic disease, currently without effective treatment and diagnostic test. Multiple pathophysiological hypotheses have been proposed, among which a variety of immune dysfunctions, persistent viral infection, auto-immune disease, and HPA axis dysfunction^2,3,5,10,11,32^. To develop diagnostic tests and effective treatments, LC pathophysiology should be understood in more detail and at molecular level.

The goal of the current study was to unravel the molecular mechanism behind LC immune dysfunction. Signal Transduction Pathways (STPs) have an important role in controlling immune cell function ^13,33,34^. STAP-STP was used before to show that STP activity in immune cells is tightly regulated in healthy individuals, while abnormal STP activity is associated with disease^13^. In addition to STPs, the p53 transcription factor is important for the innate immune function of monocytes^19,23^.

To investigate immune cell dysfunction in LC patients, STP activity of the ER, AR, PR, GR, VDR, RAR, PPARG, AHR, PI3K, MAPK, STAT3, TGFB, NOTCH, WNT, HH, JAK-STAT1/2, and NFKB STPs, and activity of the p53 transcription factor, were determined in monocytes, CD4+ and CD8+ T cells, B-cells, and NK cells obtained from LC patients and controls in the LC-CS study. Results were complemented by similar STP activity analysis of preclinical and clinical studies on viral infection of monocytes and monocyte-derived dendritic cells, and on monocytes from patients with auto-immune diseases and recent-onset Diabetes type 1. Combined results provide a completely new insight in LC immune dysfunction at the molecular level, and are indicative of an endocrinological disorder with HPA axis dysfunction as a key LC disease mechanism^12^.

### Group-wise comparison between C and LC in the LC-CS

Groupwise comparison revealed no significant (defined as p<0.01) differences in STP activity scores between LC immune cell samples and control samples of the LC-CS in any of the investigated immune cell types^35^ (Supplement Excel2). In contrast, activity of the p53 transcription factor (TF) activity was decreased (p=0.0002) in monocytes of the LC patient group (Figure 2, 3B), both in women (p=0.0044) and in men (p=0.0061) (Supplement 1 Figure S2). P53 activities in the LC group were highly variable (LC range 32.5-64.0) and partly overlapped with controls (C range 47.1-62.9), suggesting the presence of a LC subtype with low p53 activity. Serum cortisol levels did not differ significantly between controls and LC patients (Figure 3G), but revealed a gender difference. In the control (C) group serum cortisol was higher in males compared to females (p=0.0004) (Supplement 1 Figure S2). In LC, only the female subgroup showed an increase in cortisol (p=0.013) (Supplement 1 Figure S2).

**Figure 2.**
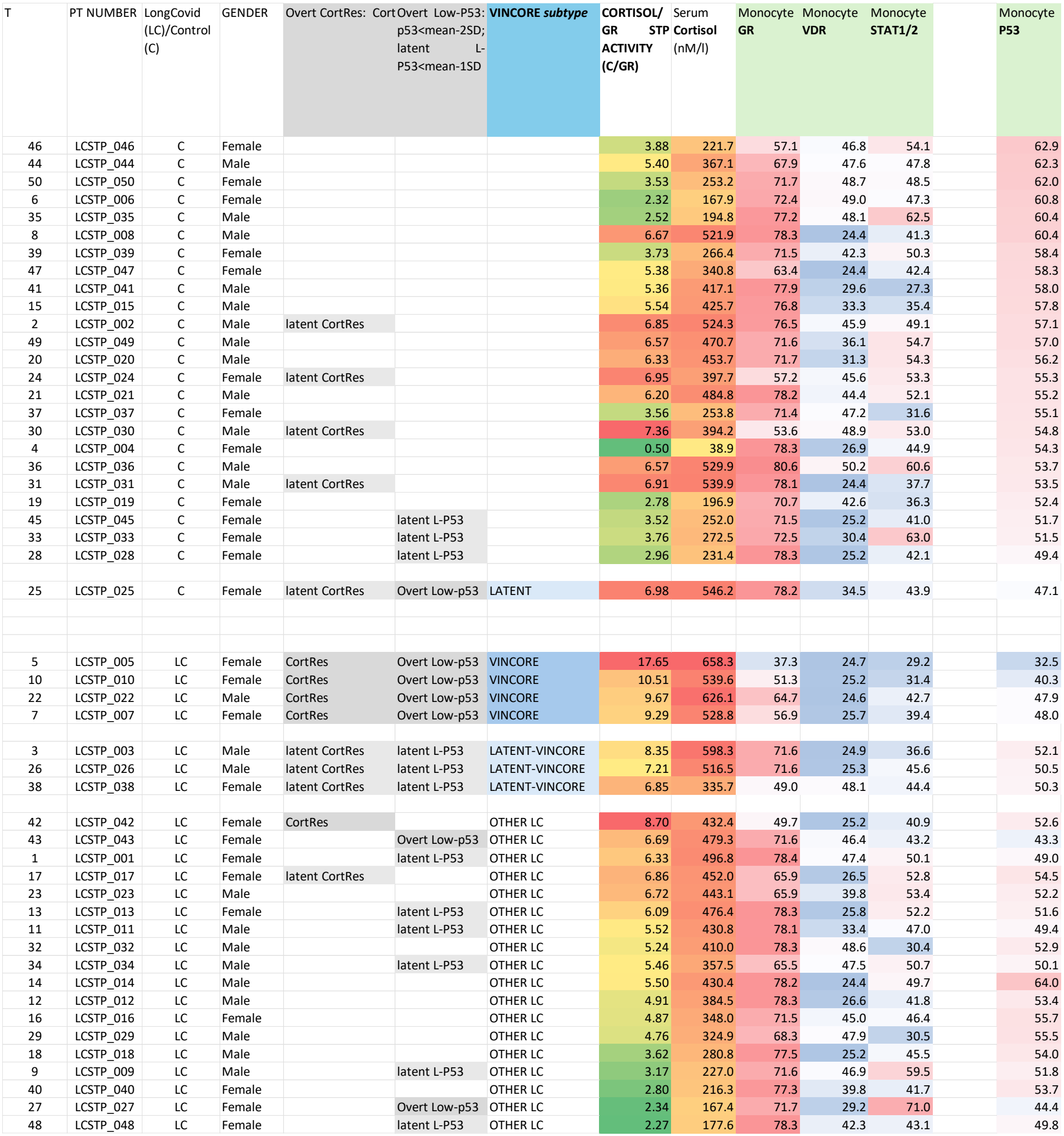
LC-CS, monocytes of control individuals and LC patients. A. Measurements per individual sample, male/female groups combined; Data columns in the excel-figures show from left to right: Cortisol/GR STP activity ratio, serum cortisol concentration, STP activity scores (GR: Glucocorticoid Receptor STP; VDR: Vitamin D Receptor STP; STAT1/2: JAK-STAT1/2 STP), and p53 transcription factor activity score. For improved visualization, STP/p53 activity scores in A-C are colored from blue (low) to red (high); cortisol/GR ratio and cortisol are coloured from green (low) to red (high).

Aside from a gender difference, these findings pointed towards a pathophysiological role for monocytes, and on the molecular level for the p53 transcription factor and the Glucocorticoid Receptor (GR) STP. Activity of GR STP is normally regulated by its ligand cortisol. The correlation between cortisol and GR STP activity in monocytes switched from positive to negative In the LC group (Supplement 1 Table S2). This indicates an inadequate response of the GR STP to cortisol in the LC group, in line with glucocorticoid resistance^36^.

Dysfunctional p53 protein and GR STP in LC monocytes are in line with the most prominently proposed LC disease mechanisms, such as monocyte dysfunction, persistent infection, and HPA axis dysfunction LC^2,4,5,9,10,11,12^. Viral infection may cause decreased activity of the p53 protein in monocytes, and HPA axis dysfunction may result in abnormal GR STP activity and glucocorticoid resistance^37,38,36,39,40^.

### Identification of a LC subtype with glucocorticoid-resistant monocytes with low p53 activity

There was significant overlap in serum cortisol and STAP-STP measurement values between C and LC groups, in line with known LC heterogeneity, suggesting LC subtypes. STAP-STP analysis provides activity scores *per individual patient sample*, a sine qua non for identification of disease subtypes. To identify LC subtype(s), the C group was used to define a ‘normal range’ for each measured parameter and values outside this range were considered abnormal. The normal range was defined as mean +/-2 SD (95% of control subjects are within this range), and less stringently as mean +/-1 SD (68% of control subjects are within this range).

With the strict criterium (normal range of mean +/-2 SD) 6 LC patients (1 male, 5 female, 24% of LC patients) and 1 C individual (female, 4%) qualified as having abnormally low p53 activity in monocytes, termed ‘overt low-p53’ (Figure 2). Using the more relaxed criterium (normal range of mean +/-1 SD) to identify ‘latent low-p53’, 15 LC patients (6 male, 9 female, 60%) versus 4 C individuals (all female, 16%) qualified (Figure 2 and 3A, see Supplement 1 Figure S2 for male and female individuals separately).

Serum cortisol is not a reliable indicator of GR STP activity and glucocorticoid resistance, and cortisol measurements in LC have provided negative or contradictory results^10,36,39,40, 41,42,43^. To investigate GR STP function at individual patient level, the ratio between serum cortisol and monocyte GR STP activity (Cortisol/GR ratio) was calculated to obtain a measure for glucocorticoid resistance of monocytes (Figure 3D). The normal range was determined as described above, and a Cortisol/GR ratio exceeding the normal range of mean +/-2 SD qualified as ‘overt cortisol resistance (CortRes)’, a ratio exceeding the normal range of mean +/-1SD was termed ‘latent CortRes’. Five LC patients (4 female, 1 male, 20% of LC patients) and none of the C subjects qualified as overt CortRes, 9 (3 male, 6 female, 36%) patients were latent CortRes versus 5 (3 male, 2 female, 20%) C subjects.

The CortRes LC group emphasizes the gender difference, with a higher incidence of CortRes in monocytes from female compared to male LC patients (Figure 2, Supplement 1 Figure S2). Four out of 5 CortRes patients (n=4, 1 male, 3 female, 16%) qualified also as overt p53-low, and an additional 3 patients qualified as both latent CortRes and latent low-p53 (n=3, 2 male, 1 female, 12%, indicating significant overlap between the two monocyte phenotypes (Figure 2, 4A). We termed these subgroups respectively *overt VINCORE* (*V*irus-*IN*duced *CO*rticosteroid *RE*sistance) and *latent VINCORE* LC subtypes, together comprising 28% of LC patients (n=7, 4 female, 3 male). Importantly, in the VINCORE subtype, activity of GR, VDR, and JAK-STAT1/2 STP activity was also decreased in monocytes (Figure 4C,E,F). The VINCORE subgroup was therefore clearly distinguishable among the LC patients, suggesting a shared pathophysiological role for CortRes and low-p53 activity. VDR and GR STPs belong to the nuclear receptor pathway family^44,45^. They are activated respectively by Vitamin D and glucocorticoids, among which the endogenous hormone cortisol. Together with p53 and the JAK-STAT1/2 STP, their activity is important for monocyte function and its antiviral activity^13,46,47,48,49^.

**Figure 4.**
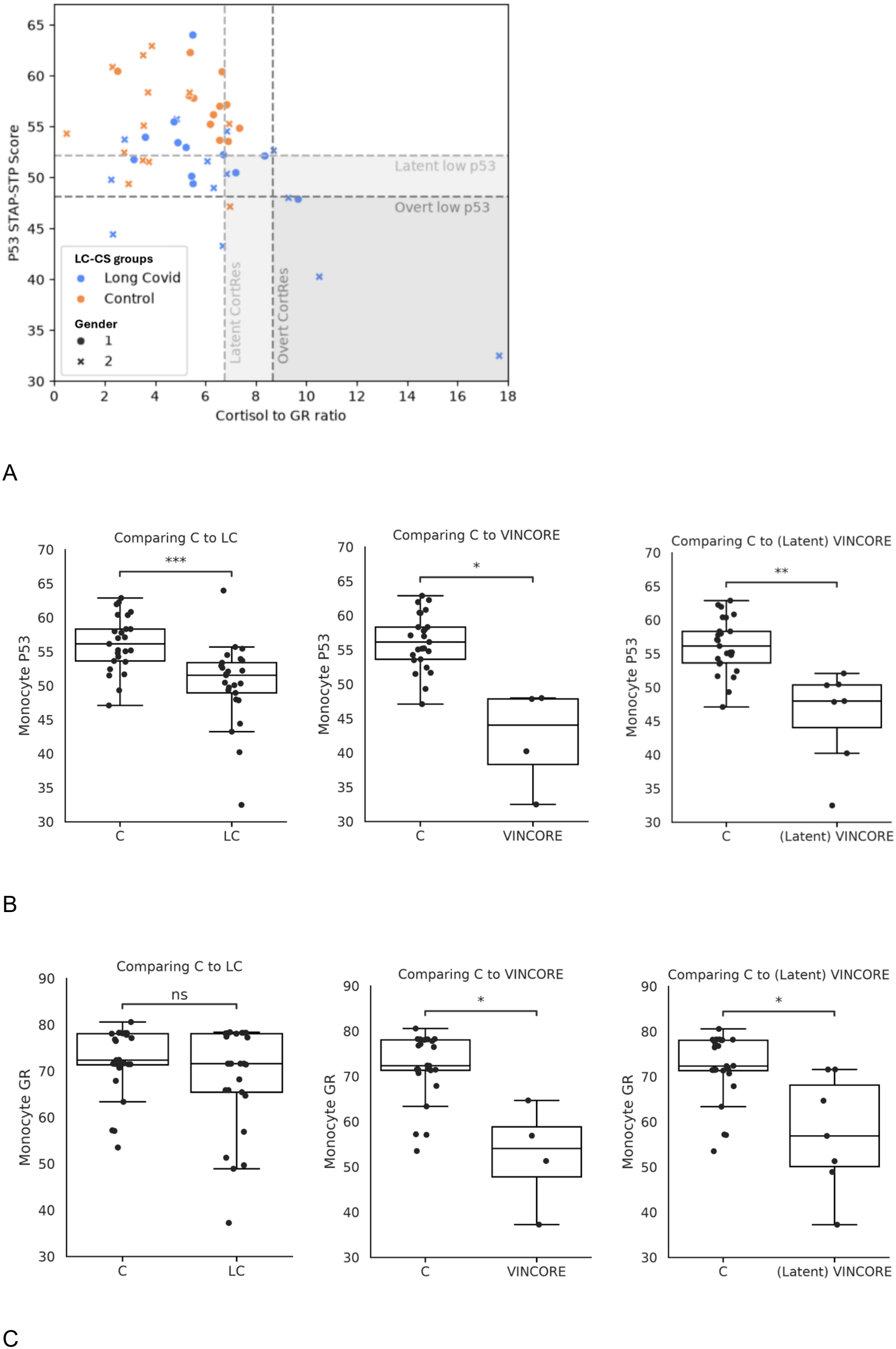
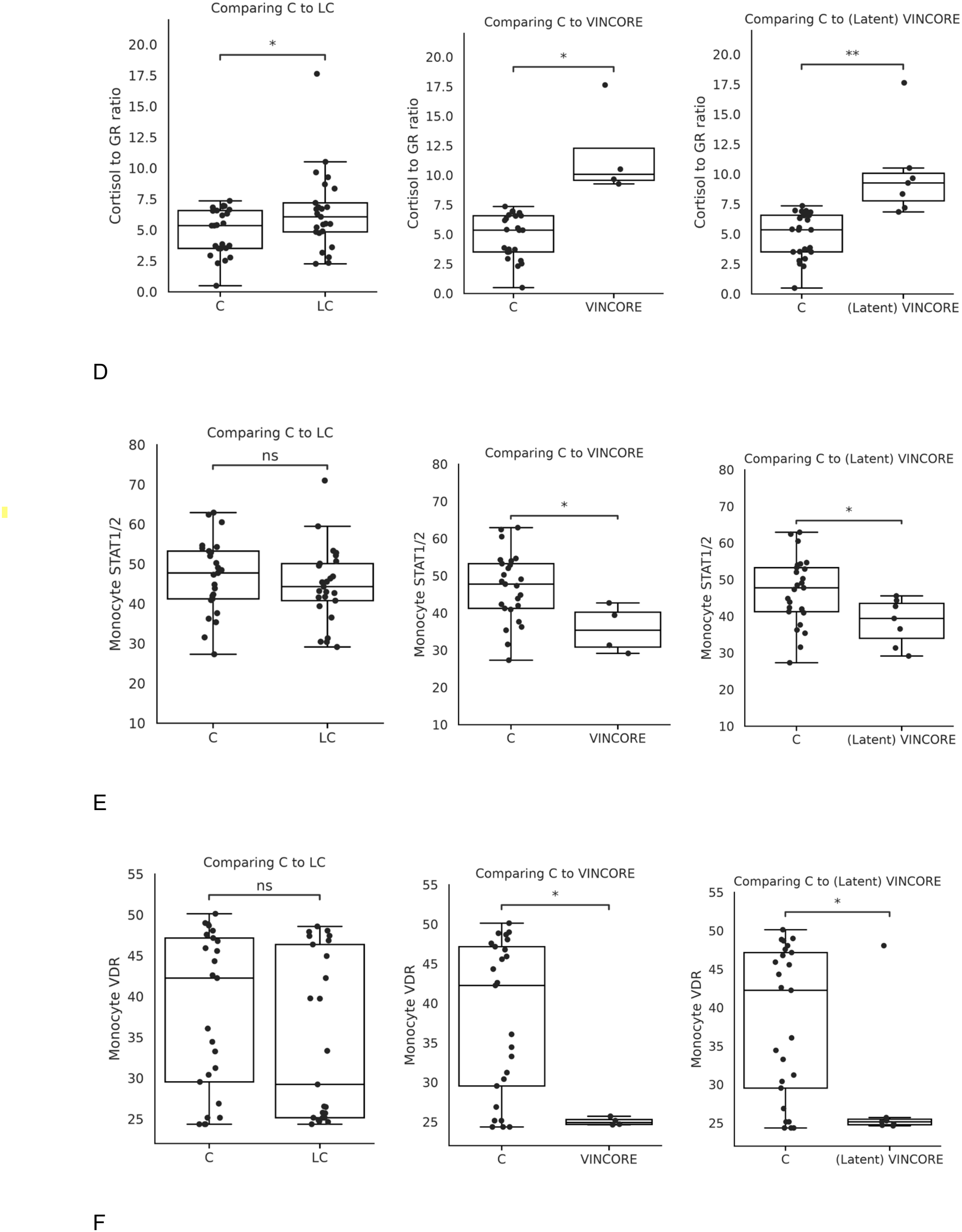
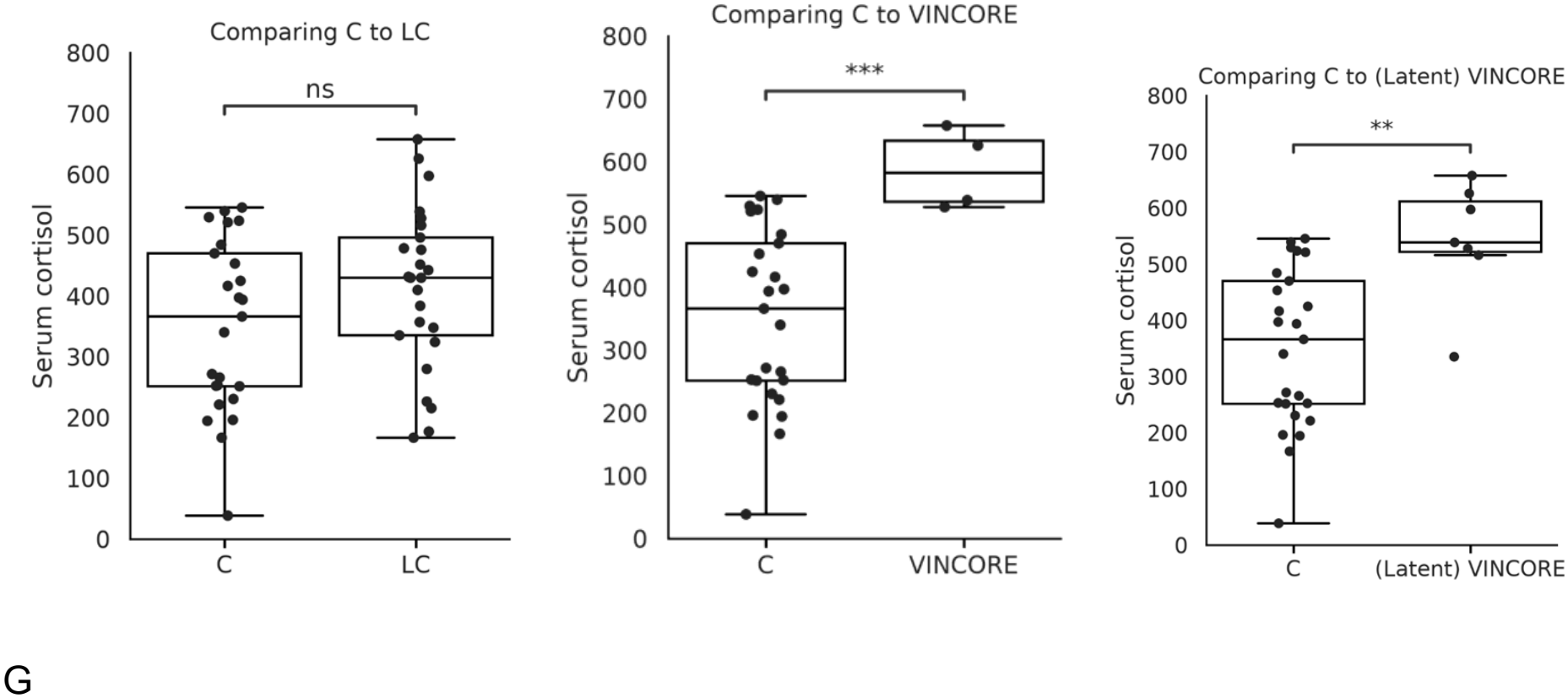
LC-CS, monocytes of control individuals and LC patients. Box plots illustrating the main findings. A. Clustering of (LATENT) VINCORE LC patient samples versus OTHER LC samples and Control (C) samples. B-E. Comparison between: C and LC (left boxplot), C and VINCORE LC subtype (middle boxplot), C and VINCORE+ LATENT VINCORE combined (right boxplot); B: p53 activity; C: GR STP activity; D: Cortisol/GR ratio; E. STAT1/2 STP activity; F. VDR STP activity; G: serum cortisol. Statistics: Except for VDR STP activity comparison (Mann-Whitney-Wilcoxon test two-sided), Statistical analysis was performed using Welch’s t-test for independent samples. Legend: ns: 5.00e-02 < p <= 1.00e+00; *: 1.00e-02 < p <= 5.00e-02; **: 1.00e-03 < p <= 1.00e-02; ***: 1.00e-04 < p <= 1.00e-03.

**Figure 4.**
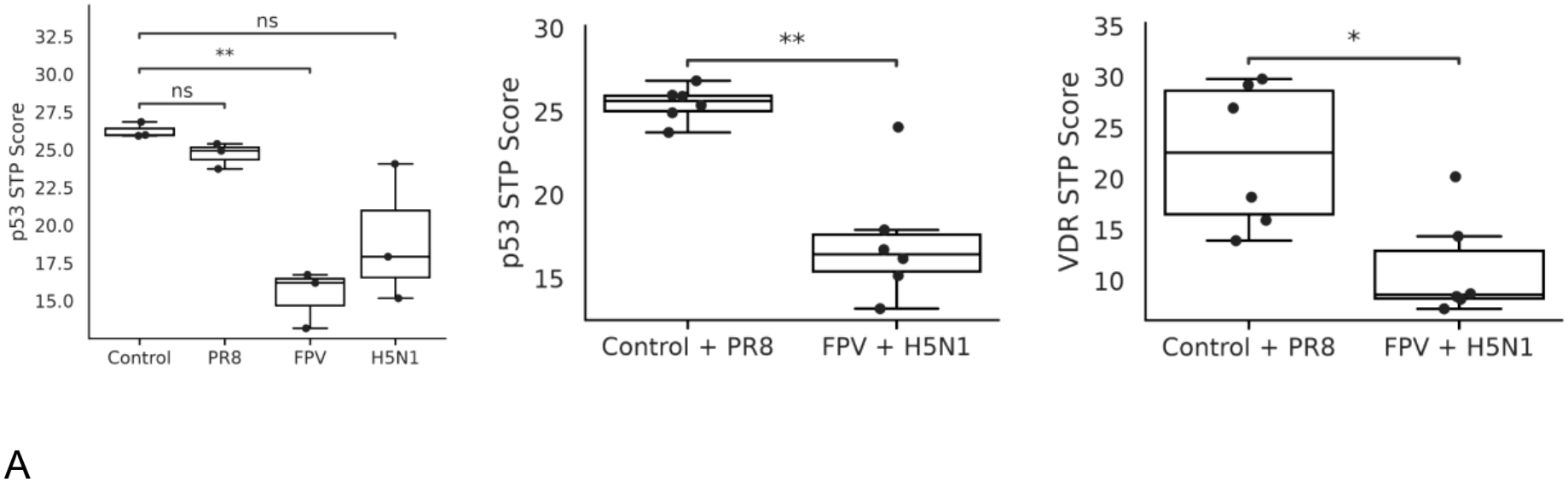
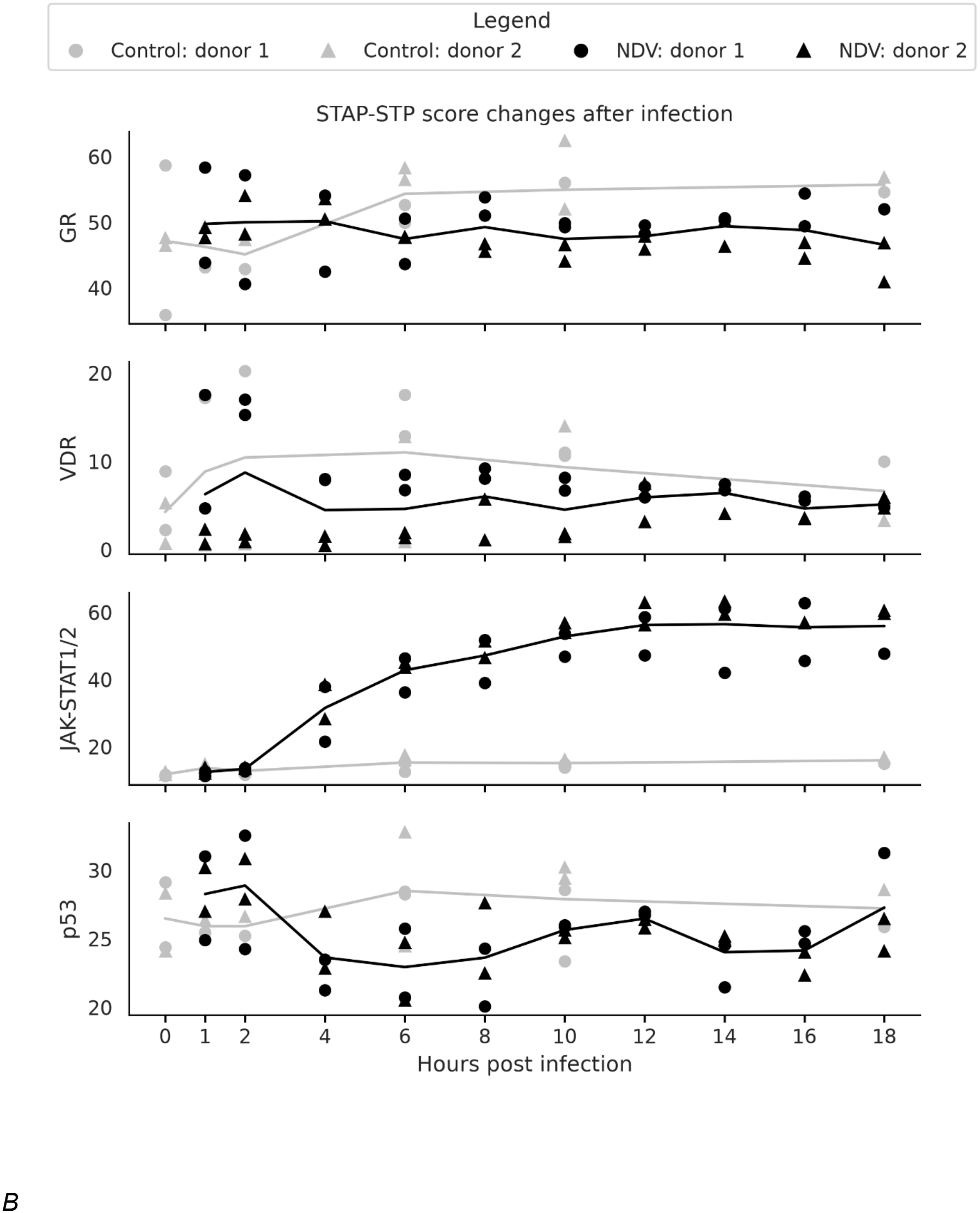
Viral infection of monocytes (A) and monocyte-derived dendritic cells (B) induces decreased P53 and STP activity. A. GSE35283 Monocytes in vitro infected with non-pathogenic (PR8) and pathogenic avian influenza (FPV, H5N1) viruses. B. Dataset GSE18791 (partly described previously^13^). Monocyte-derived macrophages infected with NDV virus compared to mock infection, at multiple time points (1-18 hours) after infection. Statistics: Except for VDR STP activity comparison (Mann-Whitney-Wilcoxon test two-sided), Statistical analysis was performed using Welch’s t-test for independent samples. Legend: ns: 5.00e-02 < p <= 1.00e+00; *: 1.00e-02 < p <= 5.00e-02; **: 1.00e-03 < p <= 1.00e-02; ***: 1.00e-04 < p <= 1.00e-03.

### Cortisol resistance in CD8+ T cells of LC patients

Monocytes appeared to be not the only immune cell type with measurable glucocorticoid resistance. In CD8+ T cells of (latent) VINCORE patients, cortisol resistance could also be detected, though less pronounced, but without decreased p53 and GR, VDR and JAK-STAT1/2 STP activity (Figure S3). No evidence for glucocorticoid resistance was found in NK cells, CD4+ T cells and B-cells of LC patients (results not shown). For reasons below, focus was kept on monocyte dysfunction in LC.

### Pathophysiology of monocyte dysfunction in LC patients: a role for viral infection

The p53 transcription factor protein has a well-established antiviral function in monocytes which can be actively blocked by viruses^37,38^. P53 plays an important role in the apoptotic process of cells, while viruses need to block apoptosis to enable persistent or latent infection. Monocytes are specifically infected by viruses, among which SARS-CoV-2^38,43,50^. Evidence for long-term persistence of SARS-CoV-2 infection in patients with Long Covid has been accumulating^2,3,50,51,52^. We proceeded to investigate whether low p53 activity in LC monocytes might be indicative of, and specific for, persistent viral infection. For this purpose, using STAP-STP, transcriptome data from virally infected monocytes were compared with data from monocytes of patients with other diseases (auto-immune). To investigate whether viral infection causes a decrease in p53 activity in monocytes, transcriptome data of two studies were available (Figure 4). *In vitro* acute infection of monocytes with the highly pathogenic avian influenza viruses FPV and H5N1 (dataset GSE3528) resulted in decreased p53 activity, with a concomitant decrease in VDR STP activity (Figure 4A). *In vitro* acute infection of monocyte-derived dendritic cells with Newcastle Disease Virus (NDV) (dataset GSE18791) caused a decrease in p53, VDR, and GR STP activity, although the reduction in VDR STP activity was only visible in cells of one of the two monocyte-donors (Figure 4B). Clearly, in cells of the monocyte lineage, acute viral infection can induce decreased p53 activity accompanied by low VDR and/or GR STP activity, remarkably similar to the observations in the LC patient subtype (VINCORE). Together these results provide circumstantial evidence for a virally induced STP and p53 activity profile resembling the LC subtype, with exception of the LC-specific decrease in JAK-STAT1/2 STP activity.

Auto-immune mechanisms have also been suggested as cause for Long Covid, reason for STAP-STP analysis of monocyte data from auto-immune studies^3^. P53 activity was not decreased in monocytes from Systemic Lupus Erythematodes (SLE) (dataset GSE51997) or Rheumatoid Arthritis (RA) *(GSE93776)* patients. Thus, an auto-immune disease mechanism is not a likely explanation for decreased p53 activity in LC monocytes, making persistent (latent) viral infection the preferred cause for decreased p53 activity (Figure 5A,B).

**Figure 5.**
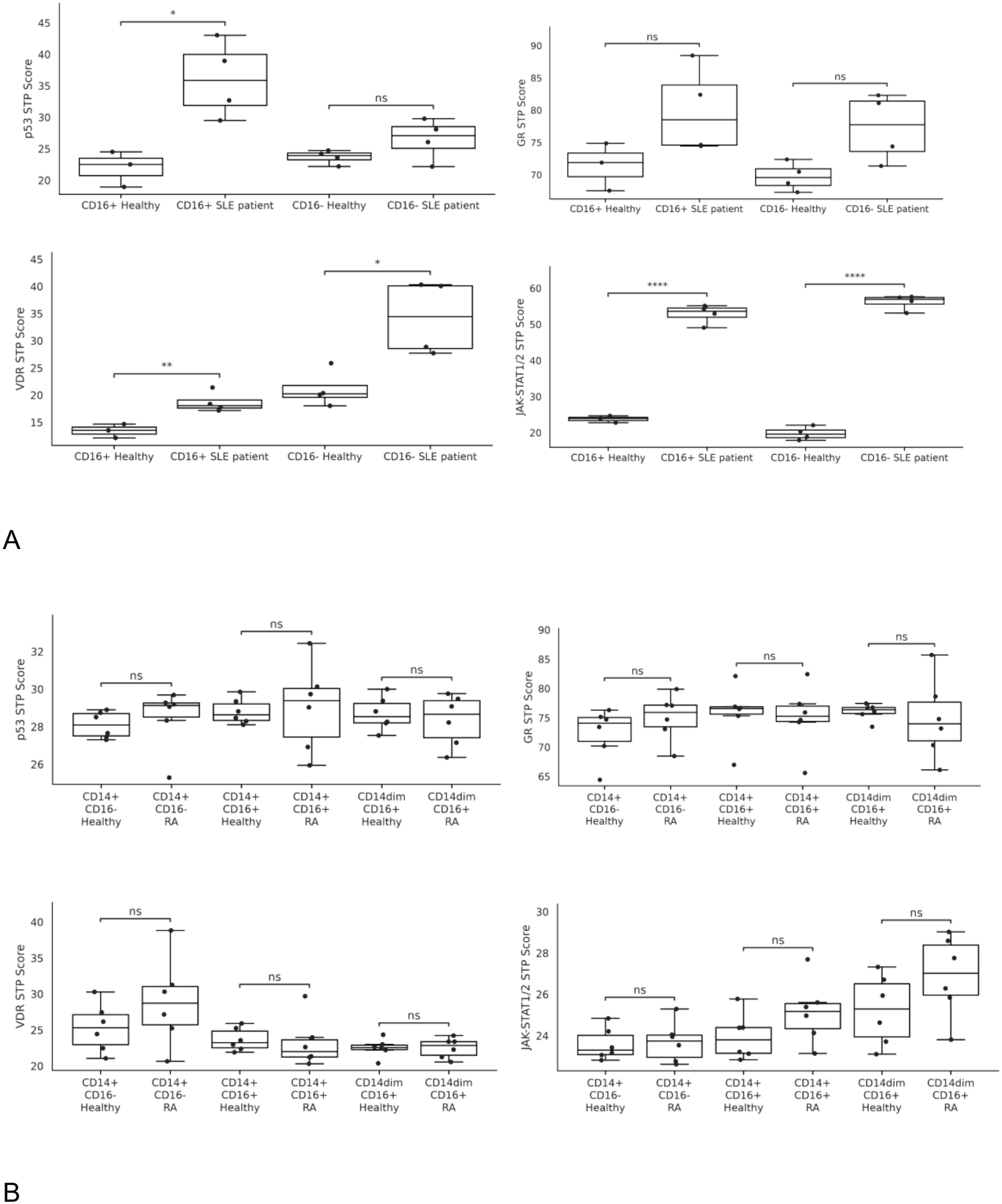
Different types of monocytes from patients with auto-immune diseases SLE and RA. A. GSE51997, CD16- (inflammatory) and CD16+ (resident) monocytes from healthy controls and patients with SLE. B. GSE93776, CD16- and CD16+ monocytes and CD14dim/CD16+ monocytes from healthy controls and RA patients. Statistics: Except for VDR STP activity comparison (Mann-Whitney-Wilcoxon test two-sided), Statistical analysis was performed using Welch’s t-test for independent samples. Legend: ns: 5.00e-02 < p <= 1.00e+00; *: 1.00e-02 < p <= 5.00e-02; **: 1.00e-03 < p <= 1.00e-02; ***: 1.00e-04 < p <= 1.00e-03.

Despite these indications for persistent monocytic SARS-CoV-2 infection, no SARS-CoV-2-specific mRNAs could be identified with standard Quantseq RNAseq, compatible with a dormant or latent infection with minimal viral mRNAs present, as recently documented for SARS-CoV-2^52^.

To investigate whether the VINCORE LC subtype profile is representative for post-infection disorders, two additional clinical datasets were available for STAP-STP analysis. One dataset contained RNAseq data on follow-up of acute Covid-19 infection up to 6 months. A second one concerned recent onset Type 1 Diabetes Mellitus, presumed to be a post-viral infection syndrome^53^ (Figure 6A,B). The acute Covid-19 follow-up study (dataset GSE198256) revealed a temporary decrease in p53 activity at three months of recovery, returning to normal levels at six months, while VDR STP activity was decreased at the six months post-infection timepoint (Figure 6A). These results suggest that monocyte p53 activity may temporarily decrease during normal recovery from acute Covid infection. In monocytes from patients with Recent Onset type 1 Diabetes (COT1D) (dataset GSE232310) the combination of decreased p53, VDR and GR STP activity was found again (figure 6B). Because cortisol levels were unknown, a Cortisol/GR ratio could not be calculated. Despite this, results underscore the conclusion that the monocyte dysfunction in patients with the VINCORE LC subtype is a late sequel of acute SARS-CoV-2 infection, and that such dysfunction may be a more phenomenon caused by an acute viral infection.

**Figure 6.**
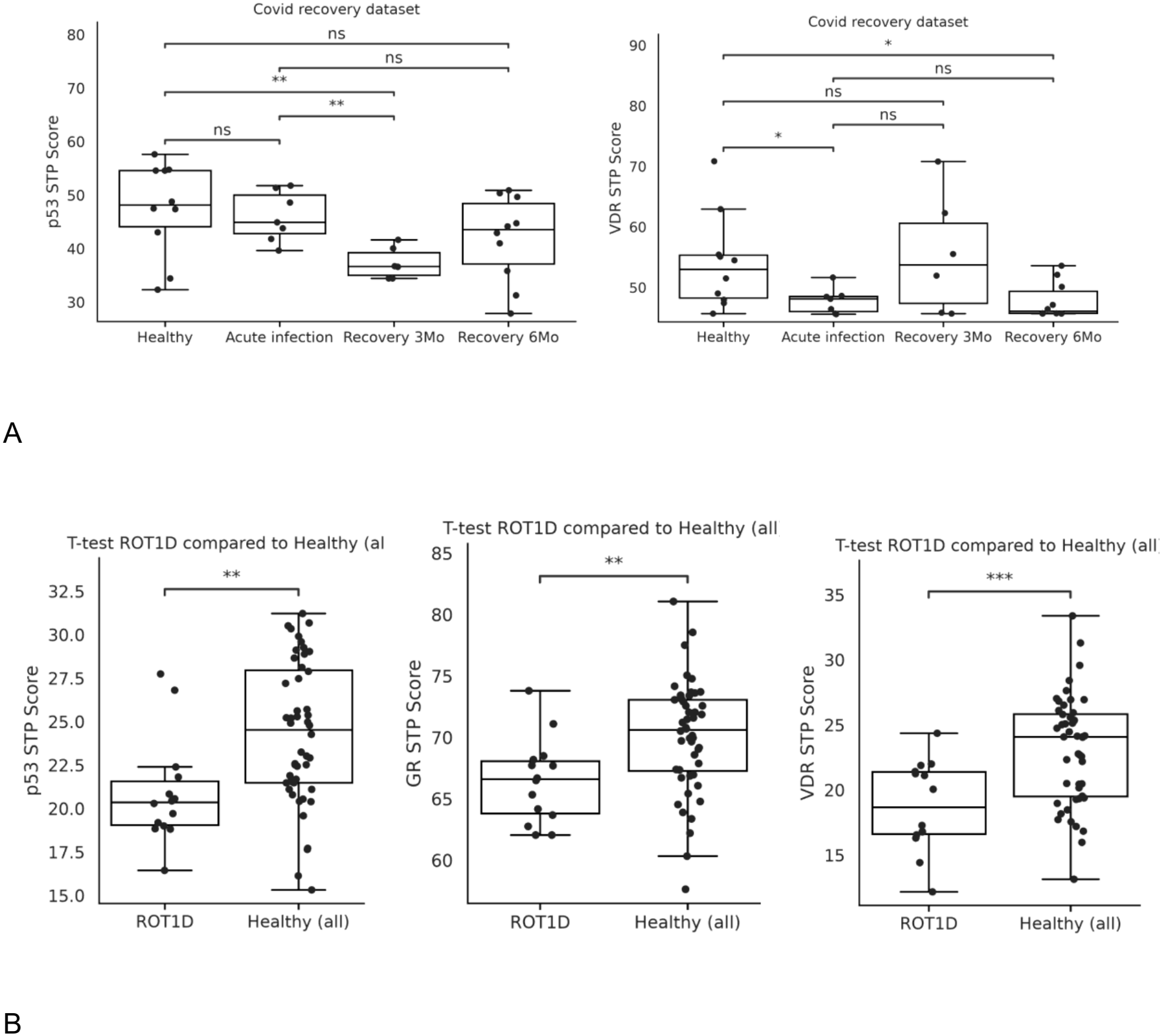
Abnormal STP activity during recovery from acute COVID-19 infection and in Recent Onset Diabetes type 1 patients. A. Dataset GSE198256. Transiently decreased P53 at three months and decreased VDR STP activity at 6 months post-Acute Covid-19 infection. Analysis of RNAseq data from monocytes of healthy individuals, and patients with acute Covid infection and at 3 and 6 months of recovery. B. Dataset GSE232310. Decreased GR, VDR and p53 STP activity in monocytes from patients with Recent Onset Type 1 Diabetes (ROT1D). Analysis of Affymetrix expression data of ROT1D patients, healthy siblings, and unrelated healthy controls. Statistics: Except for VDR STP activity comparison (Mann-Whitney-Wilcoxon test two-sided), Statistical analysis was performed using Welch’s t-test for independent samples. Legend: ns: 5.00e-02 < p <= 1.00e+00; *: 1.00e-02 < p <= 5.00e-02; **: 1.00e-03 < p <= 1.00e-02; ***: 1.00e-04 < p <= 1.00e-03.

While glucocorticoid resistance could theoretically be a local phenomenon and only present in monocytes, the concomitant increase in serum cortisol concentration suggests a systemic endocrine disorder and points towards combined dysfunction of monocytes and the Hypothalamus-Pituitary Adrenal (HPA) axis.

### STAP-STP-based diagnostic test for the VINCORE LC subtype

A prototype STAP-STP diagnostic test was defined for patients with overt and latent VINCORE LC subtype (Figure 2). Such a test requires isolation of monocytes from peripheral blood (e.g. magnetic bead extraction), measurement of mRNA levels of the target genes of the GR STP and the p53 transcription factor (for example by RNA sequencing or qPCR), and subsequent STAP-STP analysis to calculate activity of GR STP and p53. In combination with standardized serum cortisol concentration the cortisol/GR score can be calculated. VINCORE LC is diagnosed when the cortisol/GR STP score *and* p53 activity fall outside the normal range. The normal range may be defined as either encompassing 95% or 68% of healthy individuals, depending on required sensitivity and specificity of the test. Since diagnosis is based on the presence of Long Covid symptoms *plus* the VINCORE diagnostic test, specificity is sufficient when using the lower stringency diagnostic criterium for Long Covid (outside 68% normal range). Such a test is predicted to diagnose around one third of seriously affected Long Covid patients. Co-determination of activity of the VDR and JAK-STAT1/2 STP may enhance diagnostic accuracy.

## Discussion

Fundamental insight into abnormal functioning of immune cells in Long Covid has been lagging behind, despite increasing need to understand the pathophysiology at a molecular level in order to develop diagnostic tests and treatments. In this study, STAP-STP was used to measure activity of Signal Transduction Pathways and the transcription factor p53 in relevant immune cell types collected from 25 Long Covid (LC) patients and from 25 individuals (C) who recovered from acute SARS-CoV-2 without developing LC (LC-CS).

In group-wise comparisons, the only significant difference between LC and C groups was a decrease in p53 activity in monocytes from the LC group. The p53 protein plays a role in the innate immune response of cells of the monocyte lineage, in cooperation with a number of STPs^13,33,34^. Starting from this finding, a LC subtype, termed VINCORE (Virus-INduced COrticosteroid REsistance), could be identified which provides new mechanistic insight into LC pathophysiology.

Stringent criteria were used for diagnosing the VINCORE LC subtype based on STAP-STP analysis of monocyte RNAseq data, meaning that the diagnostic parameters should be outside the normal range determined on the C group. The VINCORE subtype was characterized by low p53 activity in combination with monocyte glucocorticoid resistance. Glucocorticoid resistance was defined as increased ratio between serum cortisol and monocytic GR STP activity (cortisol/GR STP). If the normal range for p53 activity and cortisol/GR STP was defined as encompassing 95% of control individuals (mean +/-2 SD), 4 patients (16%, 3 female, 1 male) fulfilled VINCORE diagnostic criteria, and this LC subtype was termed ‘overt VINCORE’. When using a normal range encompassing 68% of controls (mean +/-1 SD), the total number of diagnosed LC patients increased to 7 (28%, 4 female, 3 male). The additional 3 patients were termed as having the ‘latent’ VINCORE subtype. The VINCORE LC group had as additional characteristics decreased GR, VDR, and JAK-STAT1/2 STP activity, and increased serum cortisol concentration. By themselves these characteristics where not sufficiently specific/sensitive for use as diagnostic parameters.

While monocytes play a crucial role in the innate immune response and are considered important in SARS-CoV-2 infection, their contribution to Long Covid remained unclear^54,55^. STAP-STP analysis of transcriptome data of publicly available studies enabled exploration of the pathophysiological mechanism behind monocyte dysfunction in LC. First, monocyte p53 protein activity was temporarily decreased 3 months after acute Covid-19, suggesting that decreased p53 activity may be a common phenomenon after acute SARS-CoV-2 infection. Second, p53 activity was specifically decreased by *in vitro* viral infection of monocytes or monocyte-derived dendritic cells, while no decrease in p53 activity was present in monocytes of patients with an auto-immune disease such as SLE or RA. VDR STP activity was also decreased in virally infected monocytes and dendritic cells, similar to what we observed in VINCORE monocytes. These results suggested a viral infection with the SARS-CoV-2 virus, rather than an auto-immune mechanism, as the most likely explanation for decreased p53 and VDR STP activity in VINCORE monocytes.

Viruses are known to block p53 activity, trying to circumvent its antiviral function^37^. Indeed, SARS-Cov-2 infects multiple cell types and is one of many viruses that infect monocytes ^37,38,43,50,51,56,57,58,59,60,61^. Chronic SARS-CoV-2 infection has been detected in up to 0.5% of the population, with latent infection thought to be even more prevalent ^9,50,51,52^. Despite circumstantial evidence for persistent SARS-CoV-2 infection in VINCORE LC monocytes, no viral mRNAs could be detected using 3’ end RNA sequencing. This negative result can be explained by insufficient sensitivity of RNAseq to detect very low abundance SARS-CoV-2 mRNAs that are typically present in latent infected cells^52,43^. Our results are thus compatible with viral latency and associated establishment of a SARS-CoV-2 viral reservoir in monocytes, as proposed for Long Covid^2,9,37,48,51,50,52,62,63,64,65,66^. Decreased monocyte JAK-STAT1/2 STP activity further supports such a latent infection: SARS-CoV-2 has been described to block activation of the STAT1 transcription factor of this pathway to enable latency in monocytes^48,67,68^.

The decreased GR, VDR and JAK-STATR1/2 STP and p53 activity in LC monocytes implies impaired gene transcription by the respective transcription factor proteins GR, VDR, STAT1 and p53. Different molecular mechanisms may be responsible, such as cytoplasmic sequestration of transcription factors caused by viral proteins as described for p53, VDR and STAT1, epigenetic changes that inhibit transcription factor access to DNA, posttranslational modifications that inhibit transcriptional function reduced expression of transcription factors like GR, and ligand deficiency as may be the case for vitamin D^36,49,68,69,70,71,72^. A few possible mechanisms deserve explicit mentioning. Longer term exposure of cells to higher cortisol may have caused reduced GR protein expression, despite that we did not observe a change in GR mRNA expression (not shown)^73^. Alternatively, glucocorticoid resistance may be mediated by increased expression of a dominant negative isoform of GR, GR-beta, which counteracts the effects of the more common GR-alpha isoform^74^. Combined inhibition of GR and p53 activity by cytoplasmic binding between these proteins may result in mutual functional inhibition^75,76^. Long-lasting epigenetic modifications have been specifically described for SARS-CoV-2 infected monocytes and may conceivably interfere with activity of multiple transcription factors^77^. Low VDR activity may be caused by either vitamin D deficiency or by monocyte resistance to vitamin D^78,49,69^.

Regarding specificity of the monocyte dysfunction in LC, it was intriguing to find a strikingly similar STP and p53 activity profile in monocytes from patients with Recent Onset Diabetes type 1 (ROT1D). Unfortunately, due to lack of information on cortisol levels, glucocorticoid resistance could not be assessed in this study. However, this subtype of Diabetes type 1 is thought to be a post-viral infection disease, suggesting that the VINCORE disease mechanism disease may be a more universal phenomenon in PAIS^79,80^.

### Glucocorticoid resistance in monocytes and the relation with HPA axis dysfunction

The increased serum cortisol in the VINCORE LC subtype patients points towards monocyte glucocorticoid resistance not as a stand-alone phenomenon, but rather as manifestation of a systemic endocrine disorder, associated with HPA axis dysfunction as cause of the increased cortisol concentration^36,39,81^ (Figure 7, Supplement Figure S4).

**Figure 7.**
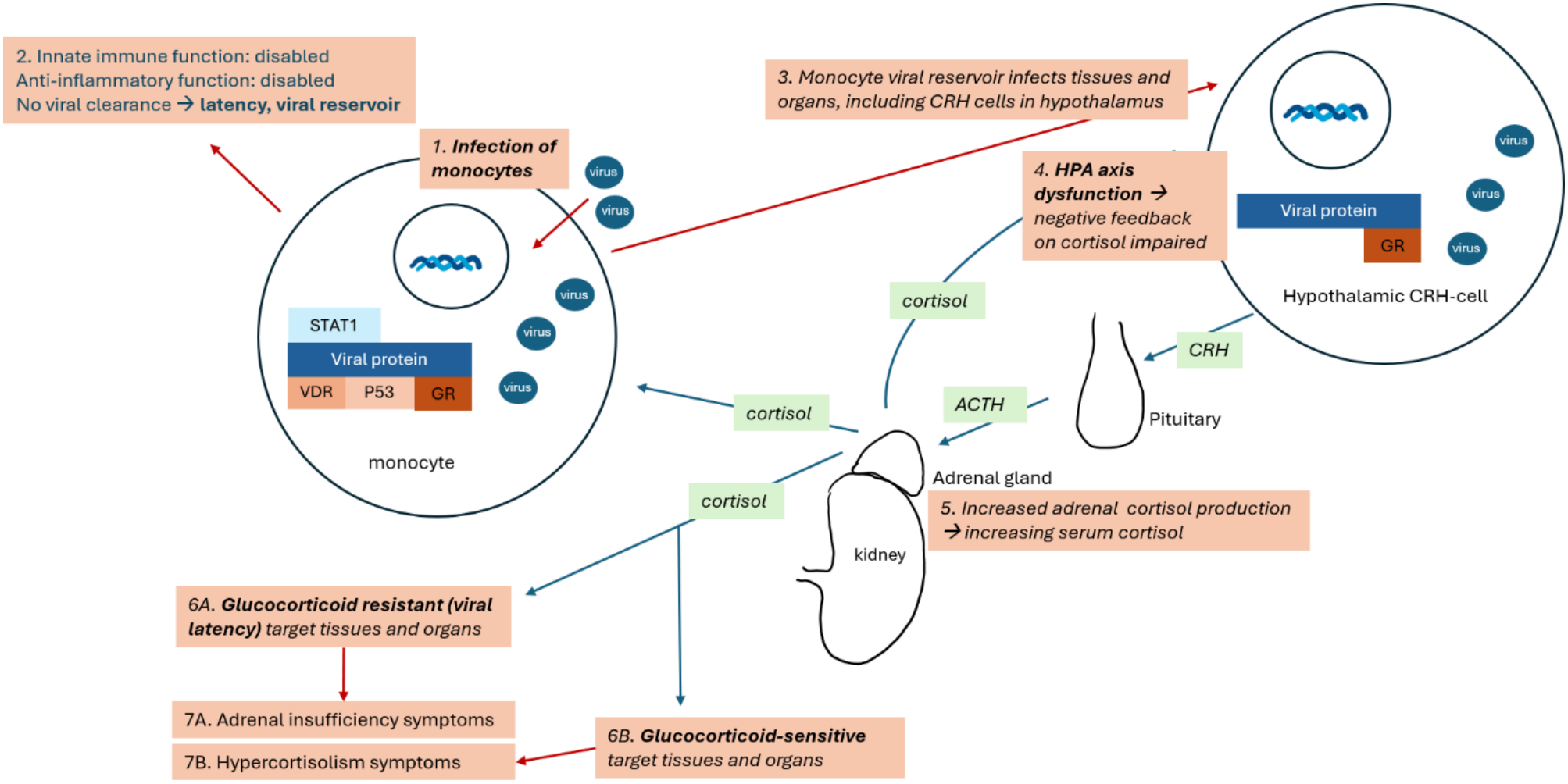
GlucRES VINCORE LC subtype, supposed disease mechanism. Viral latency, glucocorticoid resistance, and HPA axis dysfunction. 1. Monocytes are infected with SARS-CoV-2 during acute Covid-19. 2. viral proteins disable the JAK-STAT1/2, GR, and VDR STP and p53, interfering with viral clearance and resulting in viral latency. 3. Monocytes migrate and function as viral reservoir to infect other tissues/organs, including hypothalamic CRH cells. 4. Infected CRH cells develop glucocorticoid resistance, similar to monocytes, resulting in HPA axis dysfunction and impaired negative feedback on cortisol production. 5. Serum cortisol increases. 6A. Increased cortisol does not properly activate GR STP in glucocorticoid-resistant cells. 6B Increased cortisol causes abnormal activation of GR STP in glucocorticoid-sensitive cells. 7A. Decreased GR STP activity generates organ/tissue-specific symptoms of hypocortisolism (Addison-like). 7B. Increased GR STP activity generates organ/tissue-specific symptoms of hypercortisolism (Cushing-like).

Evidence for viral latency and for a dysfunctional HPA axis in LC has been reported before, but a unifying underlying disease mechanism remained elusive^2,12,41,43,50,51,82^. Based on current results we propose that a latent SARS-CoV-2 infection may cause glucocorticoid resistance in infected cells. Corticotropin Releasing Hormone (CRH)-producing brain cells that regulate HPA axis activity can be directly infected by SARS-CoV-2 or by monocytes acting as ‘viral reservoir’ to spread the virus^50,51,83^. SARS-CoV-2 infection is predicted to induce glucocorticoid resistance in CRH-producing cells, analogous to our observation in monocytes of VINCORE LC patients. The resulting HPA axis dysfunction leads to persistently increased cortisol production, which further aggravates glucocorticoid resistance in infected cells, and over a longer time frame may initiate secondary glucocorticoid resistance in non-infected cells^36,39,40^ (Supplement 1 Figure S4B). Associated chronic adrenal overstimulation may finally lead to adrenal exhaustion with dropping cortisol concentrations (Supplement 1 Figure S4C). In LC patients cortisol concentrations have been reported as highly variable between patients, likely reflecting mixed patient conditions of adrenal overstimulation and exhaustion^2,10,41^. This VINCORE LC disease mechanism explains the typical heterogenic symptomatology as well as the late-onset of LC after acute infection because systemic glucocorticoid resistance requires extended time to develop. Patient symptoms may arise from latent-infected (cortisol-resistent) cells with decreased GR STP activity and from non-infected (cortisol-sensitive) cells that respond to the increased serum cortisol with an overactive GR STP. This results in symptoms of both hypercortisolism (similar to Cushing’s syndrome) and hypocortisolism (similar to Addison’s disease), depending on affected cell types. Persistent local inflammatory characteristics in Long Covid patients, as for example described for colorectal tissue, are readily explained by glucocorticoid resistance in infected cells^52,84,85^.

### Pre-existent glucocorticoid resistance and low VDR STP activity as risk factors for LC

STAP-STP analysis of monocytes from patients who had been followed for 3-6 months after acute Covid suggested that persistent monocyte infection may be a common phenomenon in the initial months following acute infection, implying that subsequent failure to clear the virus may result in development of the VINCORE LC subtype. We propose pre-existing glucocorticoid resistance and reduced VDR STP activity as risk factors for development of viral latency and subsequent glucocorticoid resistance with HPA axis dysfunction. Acquired glucocorticoid resistance has been described for many disorders, including chronic stress, asthma, specific auto-immune diseases, neuropsychiatric diseases, and infections such as HIV ^39,40,81,86,87,88,89,90^. Vitamin D deficiency is a very common worldwide problem while acquired vitamin D resistance is present in certain auto-immune disorders^49,78^. In agreement with this, severe asthma, auto-immune diseases and sleep disturbance have been described as risk factors for LC^91,92,93^. Lower serum Vitamin D concentrations have been reported in SARS-CoV-2-infected patients who developed Long Covid^94^. Recently published clinical trial results suggest that high dose Vitamin D supplementation after acute Covid infection may have some preventive effect on LC development and may be of use for LC treatment^95,96^.

### Implications for LC therapy

Vitamin D administration has been suggested as treatment to overcome glucocorticoid resistance in asthma patients, suggesting that treatment with high dose vitamin D, or an improved vitamin D analog such as paricalcitol, may be feasible and potentially effective for patients with VINCORE LC^73^. Other therapeutic options to overcome glucocorticoid resistance are available but not well studied^36^. Administration to LC patients would probably require careful preclinical testing prior to use in a clinical study.

## Conclusion

Currently, in the absence of effective diagnostics and treatment, care of LC patients is insufficient and reimbursement difficult. Lack of a specific medical specialism in charge of this debilitating disease may contribute to suboptimal care and slow down therapy development. While aware that our results await further validation, we nevertheless suggest classification of VINCORE LC as a systemic neuro-endocrinological HPA disorder characterized by acquired glucocorticoid resistance and dysfunctional innate immunity, caused by latent SARS-CoV infection. The presented disease mechanism provides initial treatment options and rational biomarkers for drug testing and development, as well as a STAP-STP-based diagnostic test for the described LC subtype. The glucocorticoid resistance test (cortisol/GR STP activity ratio) may be widely applicable to measure glucocorticoid resistance in a quantitative manner. We expect that results on the LC disease mechanism may also be applicable to other Post-Acute Infection Syndromes (PAIS), among which infection-induced Diabetes Type 1.

## Contribution of authors

Reinier Raymakers: LC-CS design, data analysis, discussions disease mechanism, editing.

Bart Humer: organization LC-CS study, RNA isolation from patient and control blood samples.

Julia Berentschot: logistics and patient inclusion for the LC-CS.

Freek van Hemert: development of processing workflow and QC (Quality Control) for Illumina RNAseq data and Quantseq 3’ RNAseq sequencing data.

Merel Hellemons: LC-CS design and METC approval.

Paul van Swinderen: development of GR STP, VDR STP, and p53 models; statistical analysis and figures.

Wim Dik: LC-CS design, METC approval, and organization of the study.

Anja van de Stolpe: LC-CS design, data analysis and interpretation, discovery of pathophysiological mechanism, writing.

## Data availability

LEX301449: Quantseq RNAseq data from the LC-CS, will be made available in the GEO database

## Acknowledgement

We thank Wim Verhaegh and Jan Willem Bikker from CQM (Eindhoven, the Netherlands) for their help with data structuring and statistics and Laurent Holtzer for help with the figures and statistics.

## Abbreviations

AI: Artificial Intelligence
AR: Androgen Receptor
C: Control
CD: Cluster of Differentiation
CFS: Chronic Fatigue Syndrome
CRH: Corticotropin Releasing Hormone
GDPR: General Data Protection Regulation
GEO: Gene Expression Omnibus
HPA: Hypothalamic Pituitary Adrenal axis
GR: Glucocorticoid Receptor
IFN: Interferon
JAK-STAT: Janus kinas-Signal Transducers and Activator of Transcription
LC: Long Covid
LC-CS: Long Covid Clinical Study
ME-CFS: Myalgic Encephalomyelitis/Chronic Fatigue Syndrome
ns: Non-significant
PAIS: Post-Acute Infection Syndromes
PEM: Post Exertional Malaise
QFS: Q-fever Fatigue Syndrome
QC: Quality Control
RA: Rheumatoid Arthritis
SD: Standard Deviation
SLE: Systemic Lupus Erythematodes
STAP-STP: Simultaneous Transcriptome-based Activity Profiling of Transduction Path
STP: Signal Transduction Pathway
VDR: Vitamin D Receptor
VINCORE: Virally-Induced Corticosteroid Resistant LC subtype

