## SUPPLEMENTAL FILE 1 AND 2 for "A Long Covid subtype characterized by monocyte dysfunction and systemic glucocorticoid resistance as a unifying disease mechanism"

[b.humer@erasmusmc.nl](mailto:b.humer@erasmusmc.nl)

[w.dik@erasmusmc.nl](mailto:w.dik@erasmusmc.nl)

[m.hellemons@erasmusmc.nl](mailto:m.hellemons@erasmusmc.nl)

[reinier.raymakers@dcdc-tx.com](mailto:reinier.raymakers@dcdc-tx.com)

[paul.van.swinderen@dcdc-tx.com](mailto:paul.van.swinderen@dcdc-tx.com)

[freek.van.hemert@dcdc-tx.com](mailto:freek.van.hemert@dcdc-tx.com)

[anja.van.de.stolpe@dcdc-tx.com](mailto:anja.van.de.stolpe@dcdc-tx.com)

+31 6 12784841

### SUPPLEMENT 1

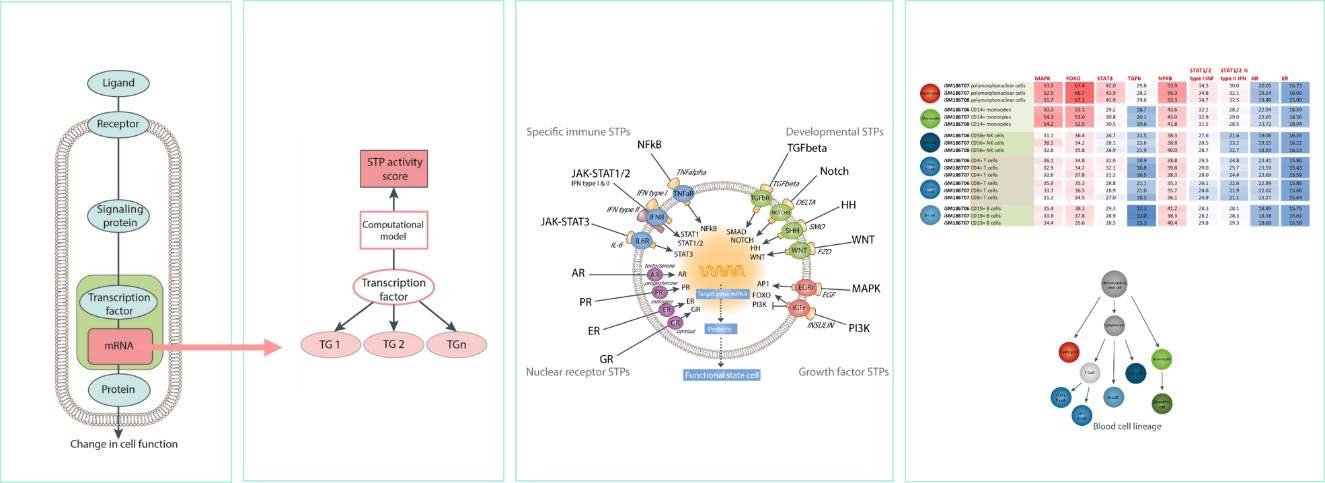

A	B	C	D

*Figure S1. STAP-STP technology*

***A. Simplified Signal Transduction Pathway (STP) in a cell.*** *A Ligand (“signal”) binds to a Receptor molecule, transmitting the signal into the cell, resulting in activation of a transcription factor, that transcribes messenger RNA (mRNA) from target genes in the DNA in the cell nucleus. mRNAs are translated to proteins which change the function of the cell in response to the signal.*

*B.* ***Development of computational STP models*** *is based on the following steps: identification of STP target genes (TG); a mathematical knowledge-based (Bayesian) computational model; calibration on “ground truth” (meaning: known STP activity) mRNA expression data; validation on mRNA expression data from multiple datasets with “ground truth” STP activity, for many cell types.* ***STP activity score****: target gene mRNA levels are used by a computational model to provide a highly quantitative STP activity score per sample.*

*C.* ***STP Profile.*** *STP analysis of RNA of a cell-containing sample (e.g. blood or tissue) generates an STP profile. An STP profile consists of the activity scores of multiple STPs: the STP profile. The STP profile contains STP activity scores of: Nuclear receptor STPs: e.g. Estrogen (ER), Androgen (AR), Glucocorticoid (GR), Progesterone (PR); Growth factor STPs: PI3K, MAPK, STAT3; Developmental STPs: e.g. TGFβ, Notch, Hedgehog (HH), Wnt; Specific immune STPs: JAK-STAT1/2, JAK-STAT3, NFkB.*

*D.* ***Example of STP analysis*** ***in immune cells.*** *Top: STP profile in different blood (immune) cell types from 3 healthy individuals (Donor 1,2,3). Each immune cell type has its own STP profile, which is highly similar between different healthy individuals, indicative of strict regulation in a healthy situation. This enables establishment of a normal range for STP activity in immune cells. Bottom: Different immune cell types originate from a blood stem cell. As expected, STP profiles of immune cell types resemble each other within a specific lineage and differ across lineages.*

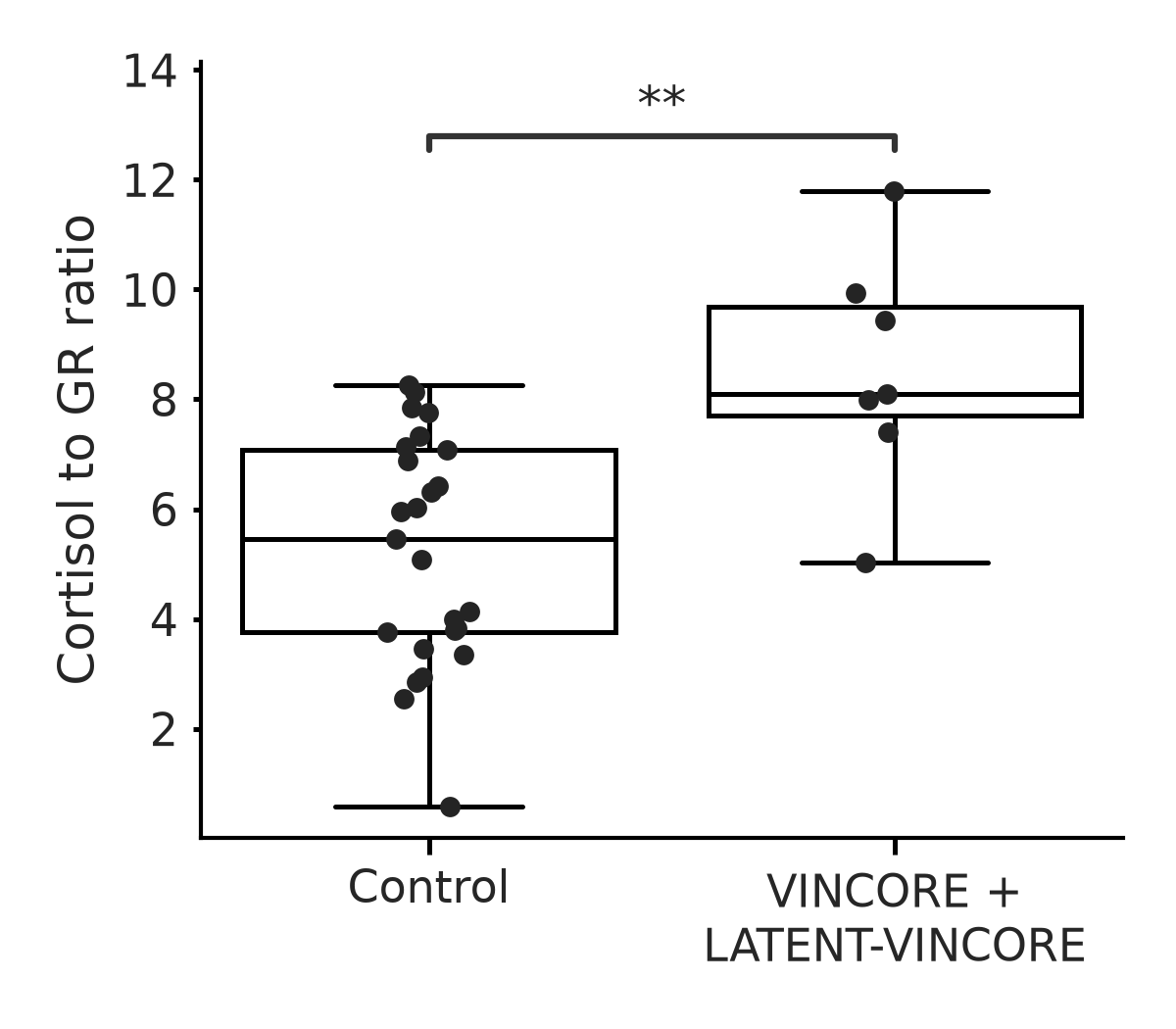

A

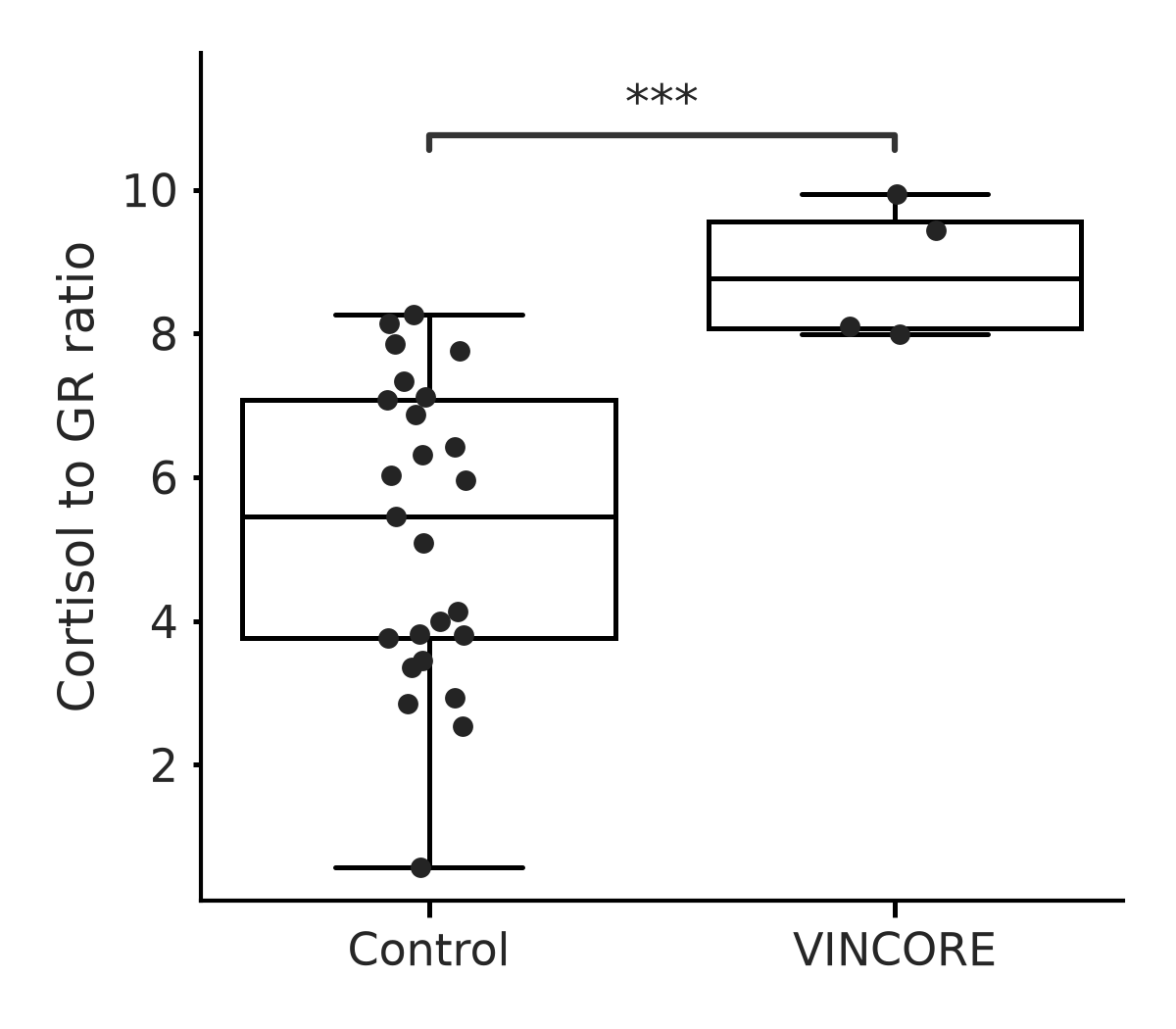

B

Fig. S2. Increased cortisol-to-GR-pathway-activity ratio in CD8-positive T cells from subjects with Long Covid. GR signaling pathway activity was determined from QuantSeq 3′-end RNA-sequencing data obtained from sorted CD8-positive T cells. For each subject, the serum cortisol concentration was divided by the corresponding GR pathway activity score to obtain a cortisol-to-GR-pathway-activity ratio. A: Ratio in recovered control subjects and a combined group comprising VINCORE and LATENT-VINCORE Long Covid subjects. B: Ratio in recovered control subjects and VINCORE Long Covid subjects, excluding LATENT-VINCORE subjects. Individual data points and box-and-whisker plots are shown. Statistical significance was determined using a two-sided independent-samples Welch’s t-test. **p < 0.01; ***p < 0.001.

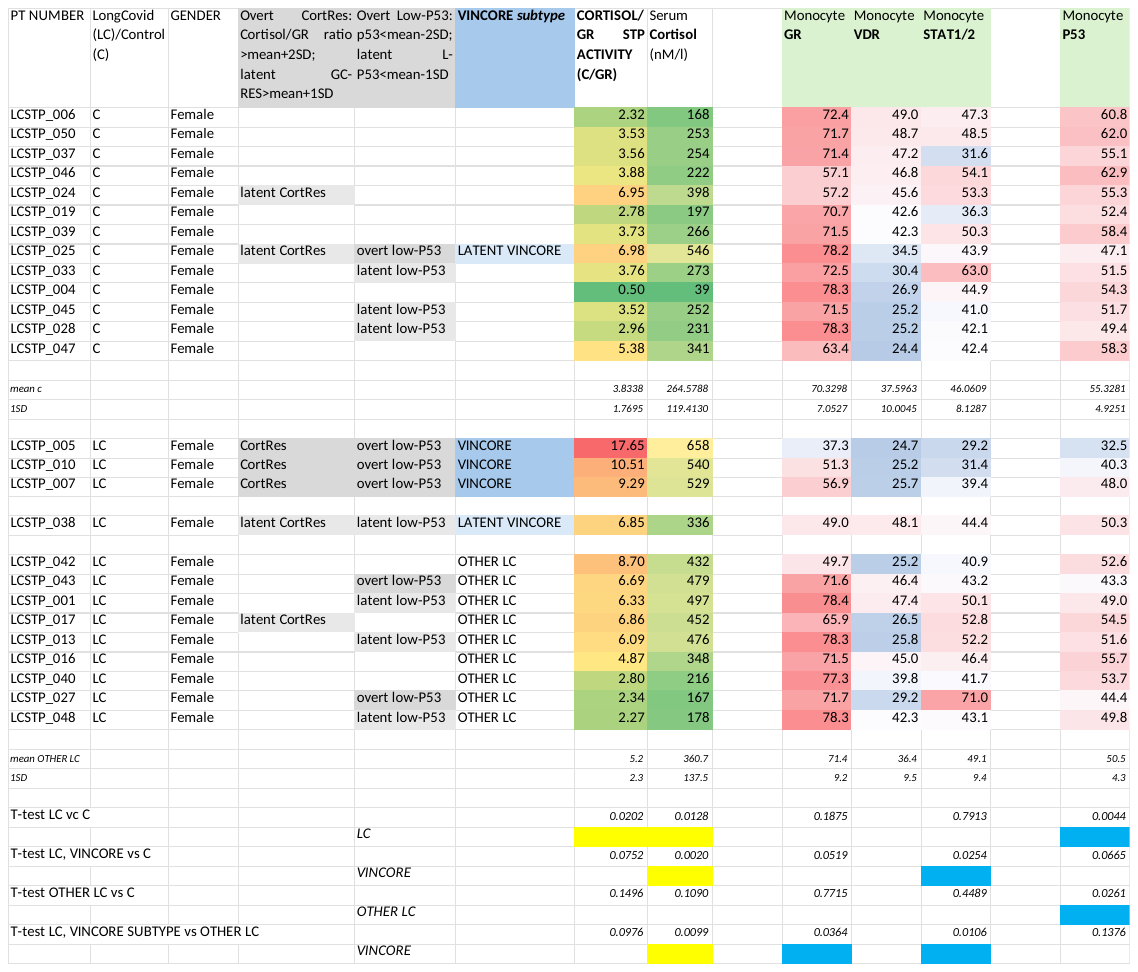

A

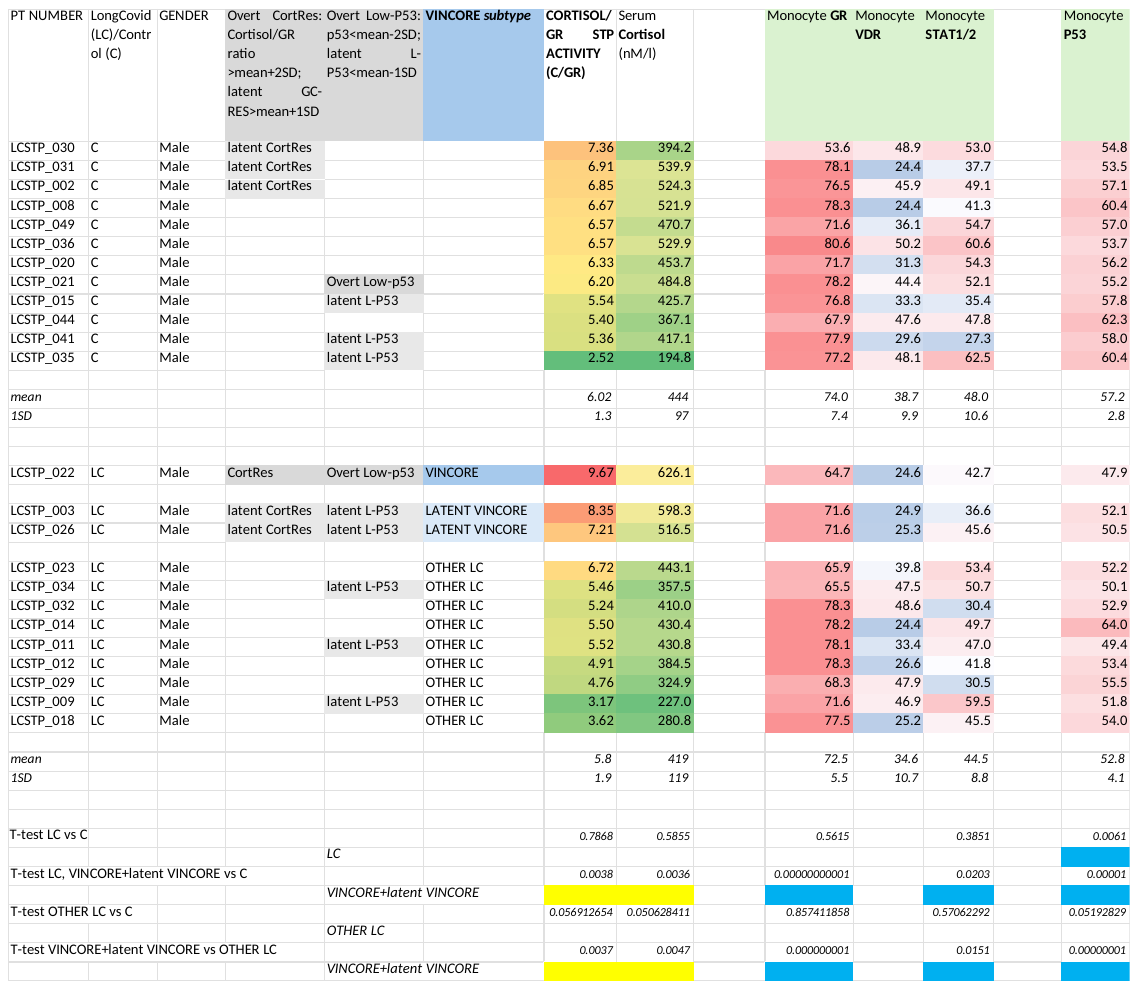

B

*Figure S3. LC-CS, monocytes of control individuals and LC patients. A. Measurements per individual sample, female group; B. Measurements per individual sample, male group. Data columns in the excel-figures show from left to right: Cortisol/GR STP activity ratio, serum cortisol concentration, STP activity scores (GR: Glucocorticoid Receptor STP; VDR: Vitamin D Receptor STP; STAT1/2: JAK-STAT1/2 STP), and p53 transcription factor activity score. For improved visualization, STP/p53 activity scores in A-C are coloured from blue (low) to red (high); cortisol/GR ratio and cortisol are colored from green (low) to red (high). A blue cell indicates “decreased” for the indicated group in the comparison; a yellow cell indicates “increased”.*

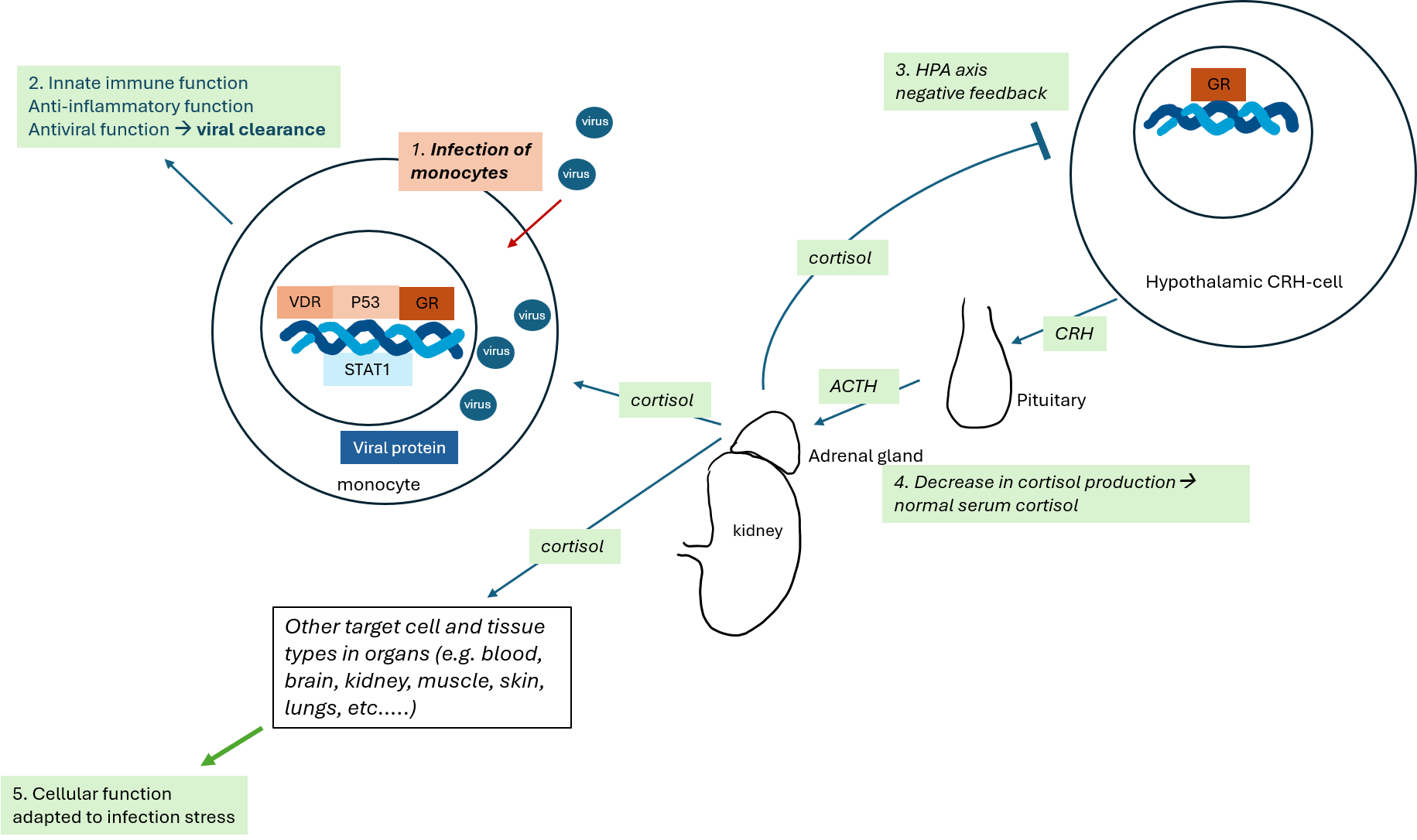

A

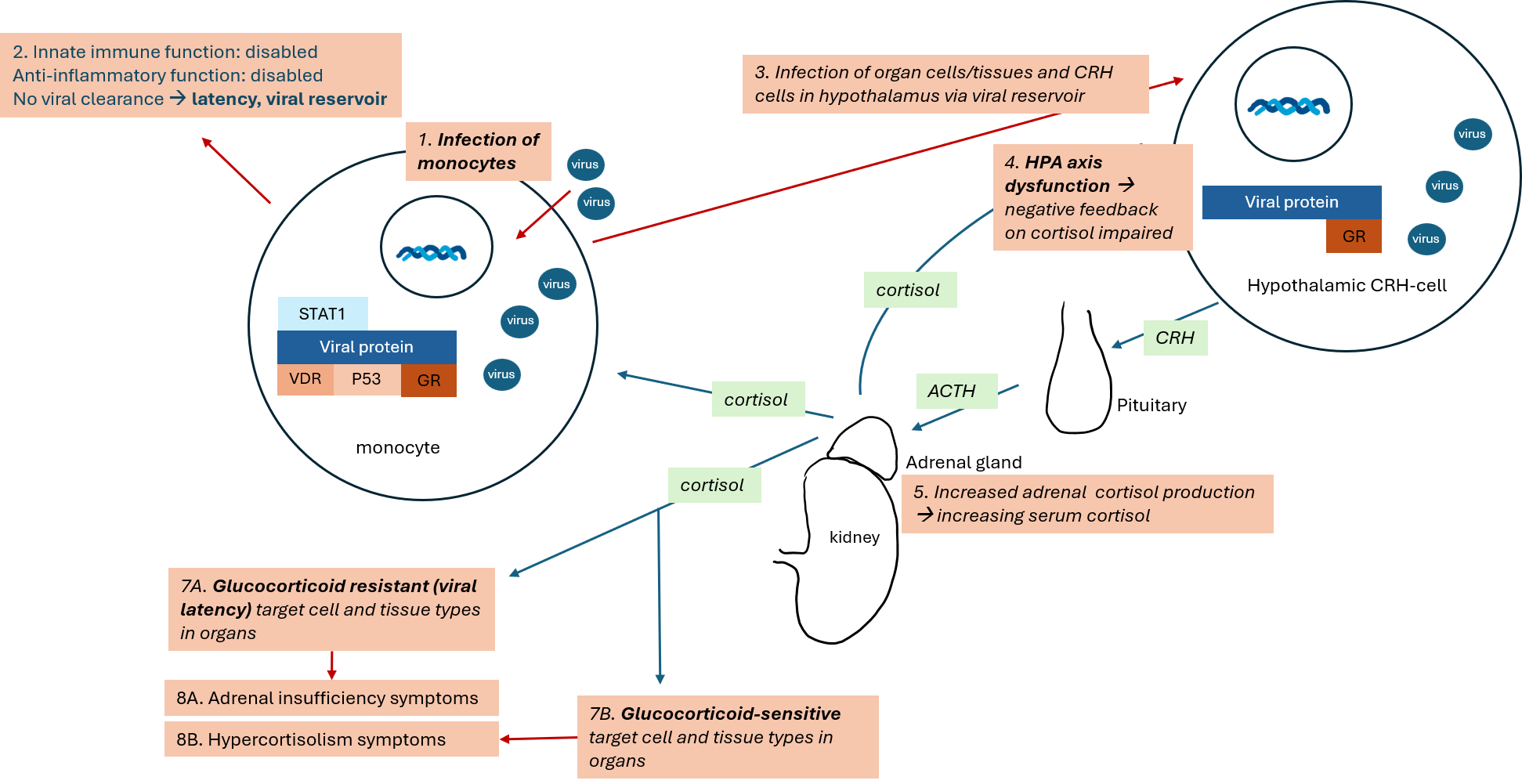

B

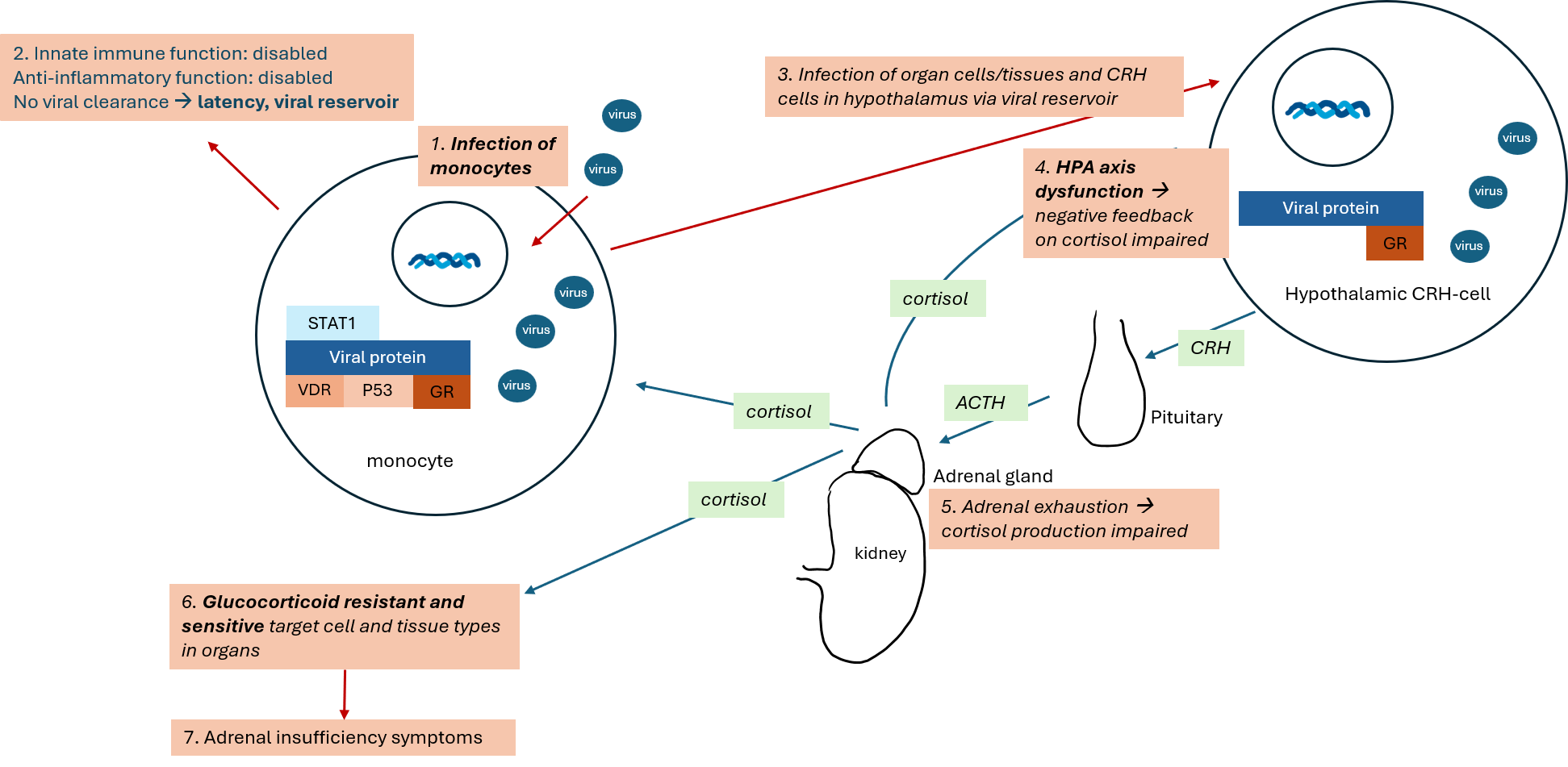

C

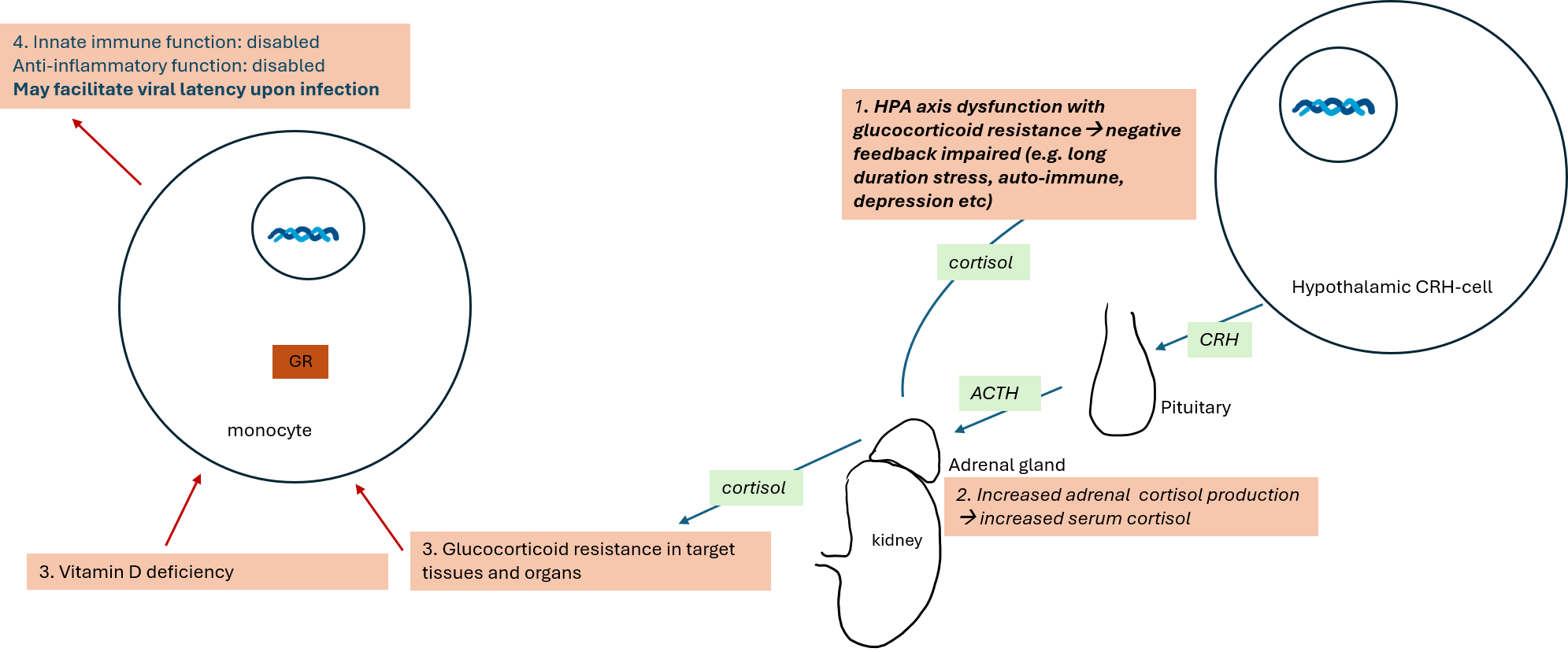

D.

*Figure S4. Proposed pathophysiological mechanism of glucocorticoid resistance and HPA axis dysfunction in the GlucRES VINCORE LC subtype.*

*A. Normal recovery after acute SARS-CoV-2 infection with viral clearance.* 1*. Monocytes are infected with SARS-CoV-2 during acute Covid-19. 2. JAK-STAT1/2, GR, and VDR STP and p53 are activated and clear the virus. 3. Increased cortisol levels due to viral infection stress are corrected by the negative feedback function of the HPA axis. 4. Serum cortisol levels normalize.*

*B. GlucRES VINCORE LC subtype: Response to SARS-CoV-2 infectionà viral latency, glucocorticoid resistance and HPA axis dysfunction. 1. Monocytes are infected with SARS-CoV-2 during acute Covid-19. 2. viral proteins disable the JAK-STAT1/2, GR, and VDR STP and p53, interfering with viral clearance and resulting in viral latency. 3. Monocytes migrate and function as viral reservoir to infect other tissues/organs, including hypothalamic CRH cells. 4. Infected CRH cells develop glucocorticoid resistance, similar to monocytes à HPA axis dysfunction and negative feedback on cortisol production is impaired. 5. Serum cortisol increases. 6A. Increased cortisol does not properly activate GR STP in glucocorticoid-resistant cells. 6B Increased cortisol causes abnormal activation of GR STP in glucocorticoid-sensitive cells. 7A. Decreased GR STP activity generates organ-specific symptoms of hypocortisolism (Addison-like). 7B. Increased GR STP activity generates organ/tissue-specific symptoms of hypercortisolism (Cushing-like).*

*C. GlucRES VINCORE LC subtype: Development of adrenal exhaustion. 1-4, similar to B. 5. continuous stimulation of the adrenal leads to exhaustion and failure to produce cortisol. 6. Low cortisol causes decreased GR STP activity in all target tissues and organs. 7. Decreased GR STP activity causes symptoms of adrenal insufficiency (hypocortisolism).*

*D. Risk factor for GlucRES VINCORE LC subtype: pre-existing glucocorticoid resistance with HPA axis dysfunction as a risk factor for viral latency. Vitamin D deficiency may further compromise monocyte antiviral function to facilitate viral latency and glucocorticoid resistance.*

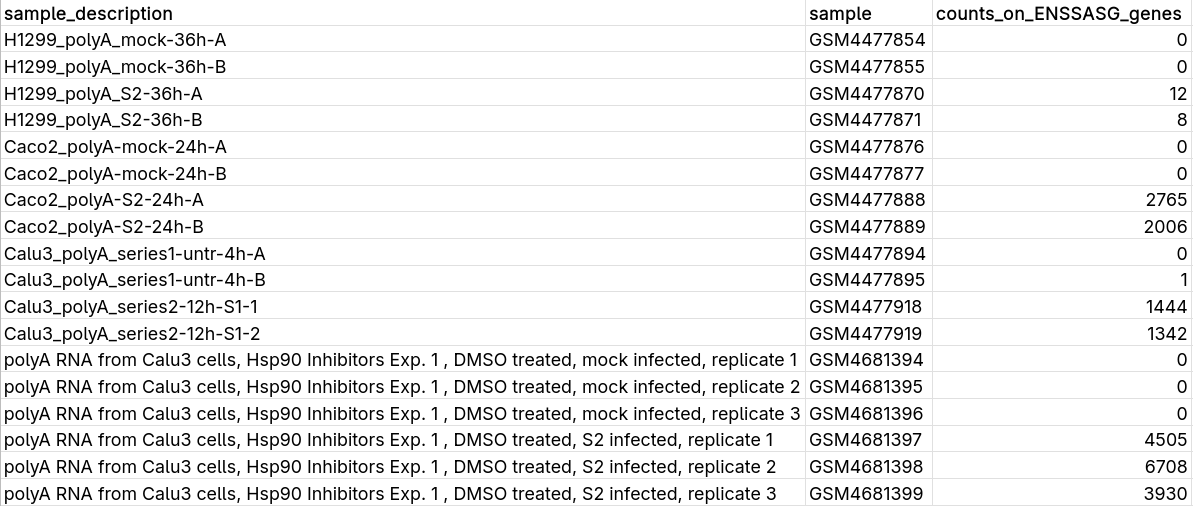

*Table S1: GSE148729*^97^*. Public RNAseq dataset used to validate the RNAseq analysis workflow to detect SARS-CoV-2 mRNA in Quantseq RNAseq data from monocytes of the LC-CS. Counts for SARS-CoV-2 mRNA-sequences. Results are in agreement with the results of the authors of the study*^97^*. The H1299 cell line contains minimal virus.*

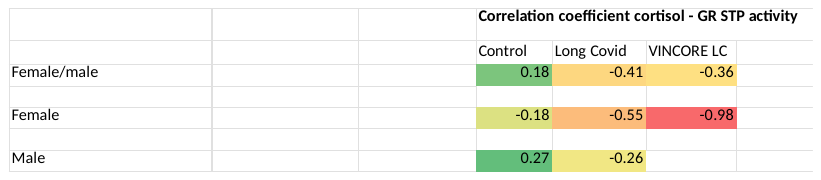

*Table S2. Correlation coefficients between serum cortisol and GR STP activity in monocytes per group (whole cohort = Female/male; Men only = Male; women only = Female). VINCORE LC = OVERT VINCORE LC subtype. Note: OVERT VINCORE, n=1 male patient.*

### SUPPLEMENT 2

#### Development of a computational model for the Vitamin D Receptor pathway.

The vitamin D receptor (calcitriol receptor) is the transcription factor of the VDR STP, a member of the [nuclear receptor](https://en.wikipedia.org/wiki/Nuclear_receptor) pathway family. [Calcitriol](https://en.wikipedia.org/wiki/Calcitriol) (the active form of [vitamin D](https://en.wikipedia.org/wiki/Vitamin_D), 1,25-(OH)_2_vitamin D_3_) binds to VDR, and forms a [heterodimer](https://en.wikipedia.org/wiki/Heterodimer) with the [retinoid-X (RXR) receptor](https://en.wikipedia.org/wiki/Retinoid-X_receptor). The VDR/RXR heterodimer binds to Vitamin D [responsive elements](https://en.wikipedia.org/wiki/Hormone_response_element) ([RE](https://en.wikipedia.org/wiki/VDRE)) in genomic [DNA](https://en.wikipedia.org/wiki/DNA) to initiate target gene transcription.

The VDR STP regulates transcription of genes involved in [intestinal](https://en.wikipedia.org/wiki/Intestinal) and [renal](https://en.wikipedia.org/wiki/Renal) transport of [calcium](https://en.wikipedia.org/wiki/Calcium) and other minerals, and plays an important role in the innate immune response^46^. Resistance to the VDR ligand vitamin D has been described in specific auto-immune diseases^49^.

For the VDR STP transcription factor, a Bayesian network-based probabilistic computational model was generated that calculates VDR STP transcriptional activity inferred from mRNA levels of a defined set of high evidence target genes of the VDR STP transcription factor.

The resulting VDR STP activity score can be presented on a log2 odds scale or a normalized scale between 0 and 100 and quantitatively reflects STP activity. Necessary target gene mRNA levels can be measured by different methods, such as microarray, RNA sequencing, and qPCR^20^.

A means to quantitatively measure VDR STP activity can be used to develop drugs that target the VDR protein as drug target, and as a diagnostic or companion diagnostic method. The generation of such Bayesian mathematical models has been described in detail before^98^.

*Selection of VDR direct target genes*

Table 1 contains the list of VDR target genes, that are transcribed upon binding of VDR to cellular DNA. These target genes are used in all VDR models, irrespective of the modality used to measure the mRNA levels as input for the model.

*Calibration and validation of VDR models for use on Quantseq mRNA data, high throughput Illumina RNAseq data, and Affymetrix expression microarray (Affy 133 2.0 plus) data*

Depending on the modality used to measure mRNA expression values, either one generic VDR model or separate VDR STP models were developed for preferred use on epithelial samples (VDR-E) and on blood samples (VDR-B), and a generic model to be used on any cell type (VDR-G).

The validated VDR models are applicable to multiple transcriptome/target gene measurement modalities, such as Affymetrix microarrays, RNAseq, Qauntseq-based 3’ prime end RNAseq.

VDR models are calibrated on a ‘ground truth’ dataset containing samples with known inactive VDR STP and activated VDR STP, where activation is induced in a cell line using a vitamin D compound or synthetic analog. After calibration the VDR model is frozen.

Validation of the VDR STP models is performed by applying the VDR STP models to ‘ground truth’ datasets, with known VDR STP activity.

Calibration and validation Affymetrix and Illumina RNAseq datasets are from the public database GEO; Quantseq RNAseq data are proprietary.

Activity score of the VDR-STP is presented as log2 odds score or as a normalized activity score obtained by normalizing the log_2_(odds on:off) to values between 0 and 100. The normalized activity scale has the advantage of enabling comparison between Affymetrix-models based on target probesets (usually multiple probeset values per target gene) and RNAseq-models that use target gene counts as input, since the range of the log_2_(odds on:off) of a model is highly dependent on the number of input variables (which is higher in Affymetrix models because of the probeset-input).

a. *Calibration and validation of VDR STP models for Affymetrix H*[*uman Genome U133 Plus 2.0 Array data*](https://www.thermofisher.com/order/catalog/product/900466) *(Figure 2).*

VDR STP models were developed for preferred use on epithelial samples (VDR-E) and on blood samples (VDR-B), and a generic model to be used on any cell type (VDR-G).

- Calibration dataset for VDR-B and VDR-G model: GSE46268: Monocytes derived from four independent healthy blood donors that were stimulated with control (CTRL), or 1,25D3 at 10-8M for 18 hours.
  - Validation dataset for VDR-B and VDR-G model: GSE13762: Human monocytes were obtained from buffy coats from healthy donors by Ficoll gradient centrifugation followed by immunomagnetic cell separation with anti-CD14-conjugated microbeads. Monocytes were treated with 10 nM 1,25-dihydroxyvitamin D3 or vehicle 14 hours after plating for 12 hours (differentiating dendritic cells) or 5 days (immature dendritic cells).
  - Validation dataset for VDR-E and VDR-G model: GSE15947: RWPE1 (prostate cancer) cells were treated with medium containing 100 nM of 1,25(OH)2D or vehicle (0.1% ethanol) for 6, 24 or 48 hours (n=4 per treatment, 24 total samples).
  - Validation dataset GSE19670 for VDR-E and VDR-G model: SKBR3 (breast cancer) cells expressing p53R175H, transfected either with siRNA for p53 (p53i) or with control LacZ siRNA, 48h after transfection, three samples of each transfection were treated with Vitamin D (1a25(OH)2D3, D3;100nM) for different time points; 8 hours, 20 hours and 50 hours.

*Conclusion*: Blood, epithelial and generic Affymetrix VDR STP pathway models correctly infer VDR STP activity.

b. *Calibration and validation of VDR STP model for High throughput Illumina RNAsequencing data (Figure 3).*

- Calibration dataset: GSE246309. THP1 cells were stimulated with 20 nM PMA for 16 hours. PMA-differentiated THP-1 cells were treated with vehicle (DMSO:EtOH), RARa agonist (100 nM AM580) and/or VDR agonist (100 nM calcitriol or 1,25-vitD) for 6 hours.
- Validation dataset, blood cells. GSE209698. Human peripheral blood mononuclear cells (PBMCs) from blood samples of 4 healthy donors and differentiated to Macrophages (MDM). MDMs were differentiated in presence of 1,25 di-hydroxyvitamin D3 to obtain D3-MDM. 1,25 di-hydroxyvitamin D3 was added to the culture media at a final concentration of 1 nM and replenished every 24 h for six days.
- Validation dataset, epithelial cells.GSE267396: A non-malignant African American prostate cell line, RC77N/E, was treated with 10nM of vitamin D metabolite, calcitriol, for 24 hrs (in triplicates).

*Conclusion*: The Illumina RNAseq VDR STP pathway model correctly infers VDR STP activity.

c. *Calibration and validation of VDR STP model for Quantseq (3’end) RNAsequencing data (Figure 4).*

- Calibration dataset (proprietary). MCF-7 (breast cancer) cells were treated with a synthetic vitamin D analog, Calcitriol, for 24 hours, in a concentration of 100 nM to generate samples with a ‘ground truth’ active VDR STP.
- Validation dataset (proprietary). A549 (lung cancer), U87MG and M059K (glioblastoma) cells were treated with vitamin D analog Calcitriol for 24 hrs at a concentration of 150 nM.

*Conclusion*: The Quantseq RNAseq VDR STP pathway model correctly infers VDR STP activity.

Gene name

CAMP

CD14

CLMN

CYP24A1

LILRB4

LRRC25

MAPK13

SEMA6B

THBD

THEMIS2

TREM1

*Table 1. List with selected VDR STP target genes, used in the VDR STP model*

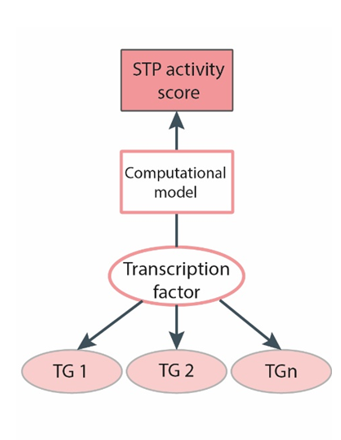

*Figure 1. Computational model for STPs and VDR STP* ^14^*. Bayesian network-based probabilistic computational model calculates STP activity from mRNA levels of a defined set of high evidence target genes of the STP-associated transcription factor. STP or VDR STP activity score is on a normalized 0-100 scale.*

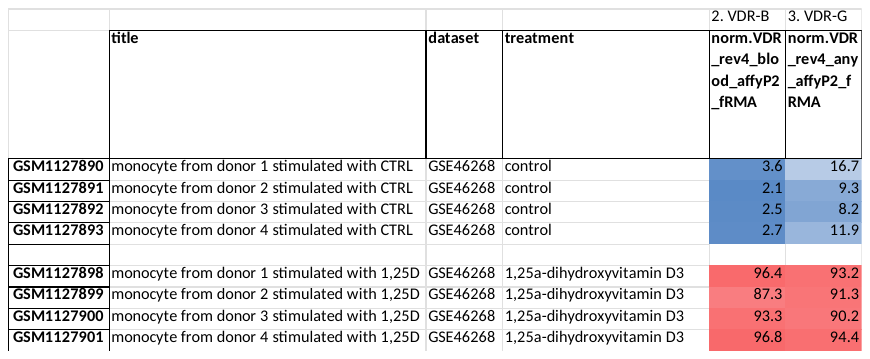

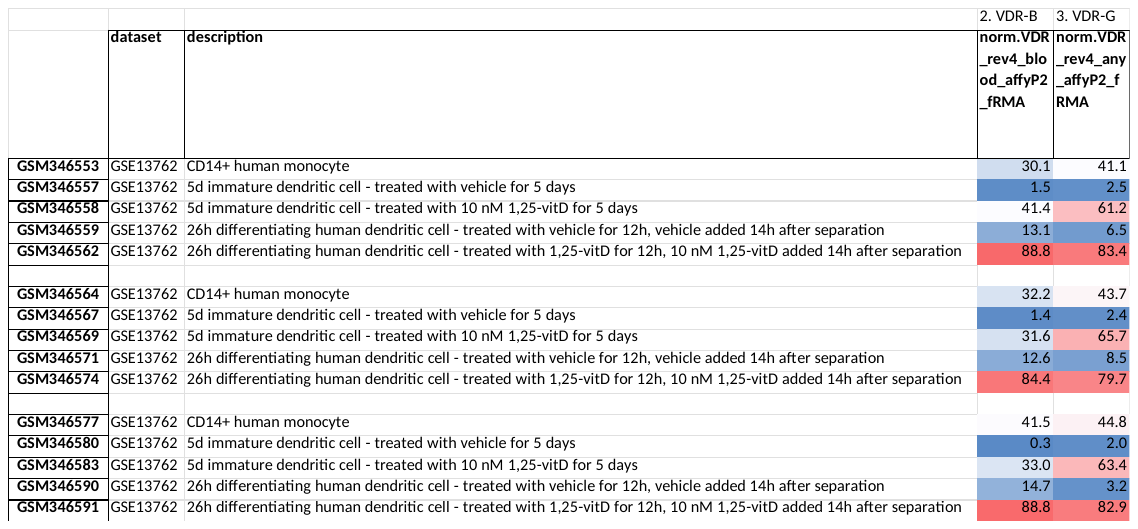

B

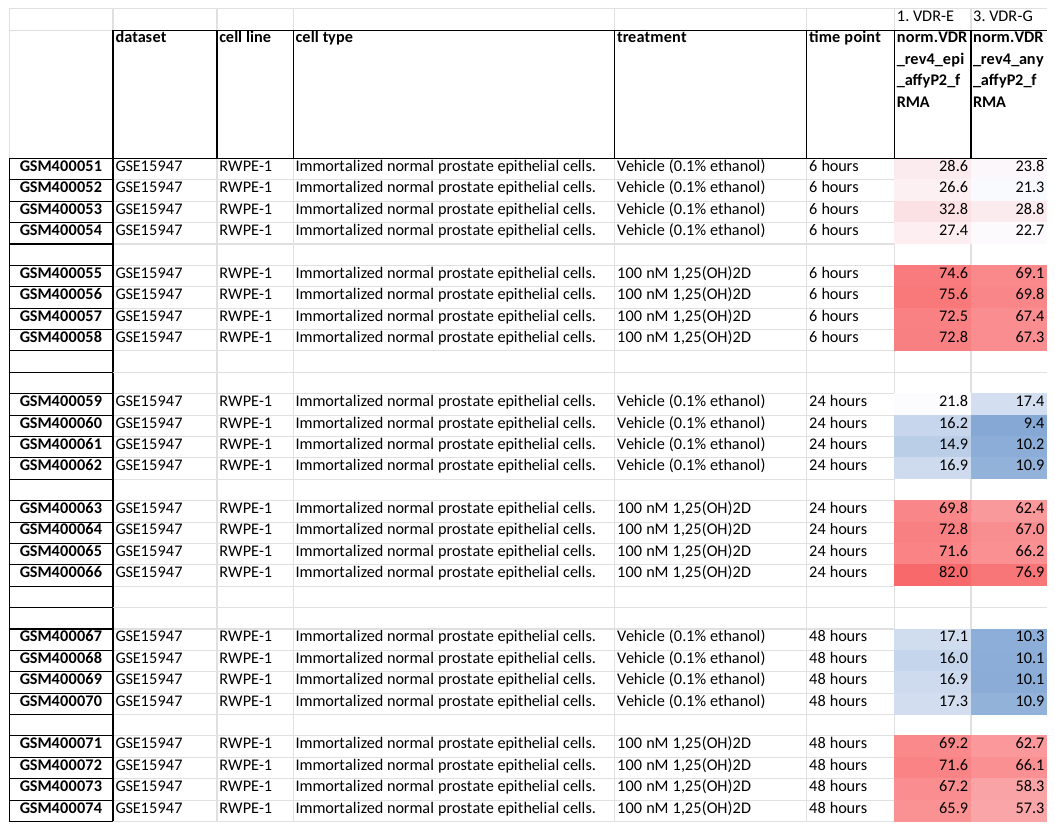

C1

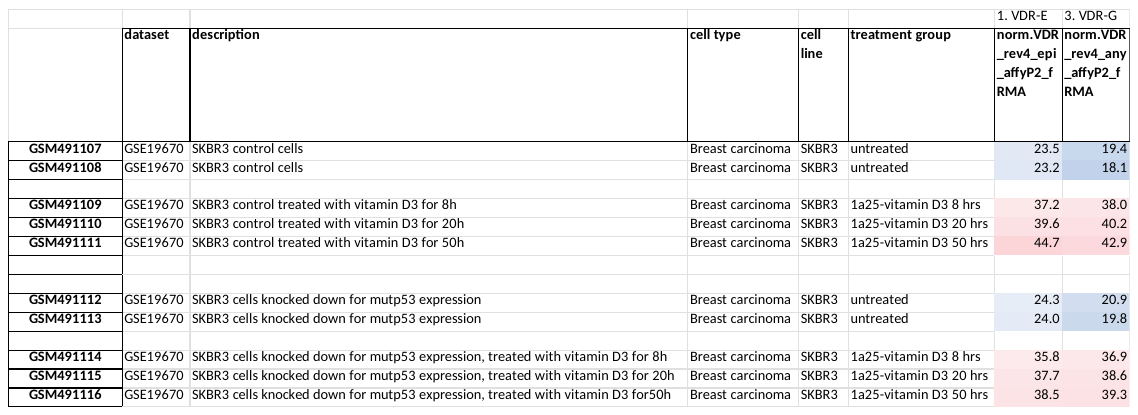

C2

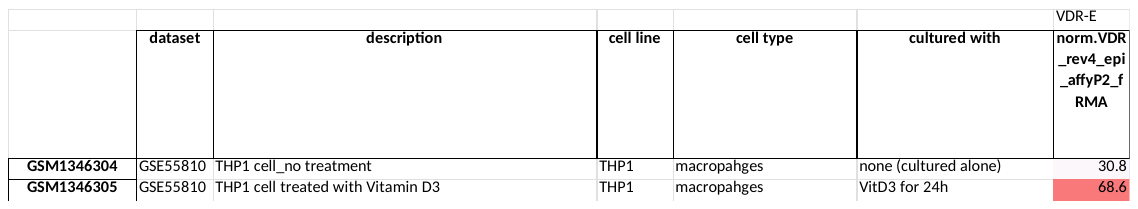

*Figure 2. VDR models for Affymetrix H[uman Genome U133 Plus 2.0 Array data.](https://www.thermofisher.com/order/catalog/product/900466)*

*Calibration and validation of the VDR models for use on transcriptome data from Human Genome U133 Plus 2.0 Arrays. VDR-E STP model is for use on data from epithelial (E) cells. VDR-B model is for blood (B) cells, and VDR-G is a generic (G) model for use on all cell types. STP scores (column 1,2,3) are presented on a normalized 0-100 scale.*

A. *VDR-B calibration, VDR-G validation. Dataset GSE46268, used to calibrate the VDR-B model for use on blood cell types. Monocytes from healthy donors, untreated control and Vitamin D-treated. STAP-STP scores for 3 Vitamin D computations models. The VDR-B model (2) is calibrated on these 3 inactive (untreated) samples and 2 samples treated with Vitamin D to activate the VDR STP. For the VDR-G model this is a validation dataset.*
B. *VDR-B and VDR-G validation datasets. GSE13762. Immature dendritic cells are treated with Vitamin D as indicated in the sample annotation column.*
C. *VDR-E and VDR-G validation datasets.*
   1. *GSE15947. Prostate cells were treated with Vitamin D during 6, 24, and 48 hrs.*
   2. *GSE19670. Breast cancer cells, p53 mutant or with p53 knock down, were treated with Vitamin D.*
D. *VDR-E, VDR-B, VDR-G validation dataset. GSE55810*

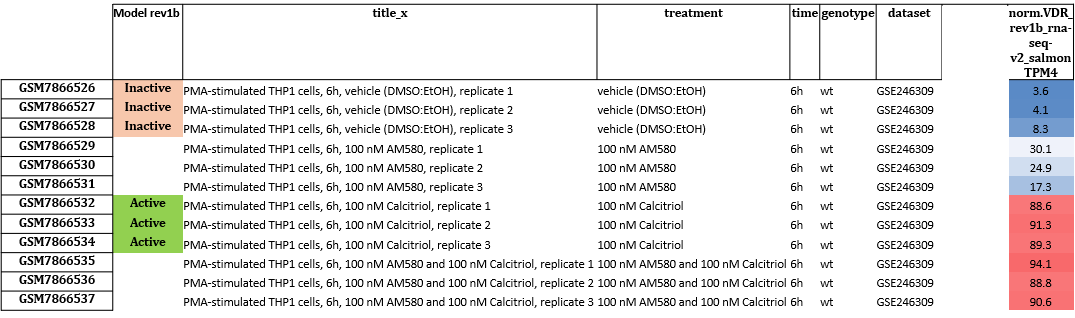

A

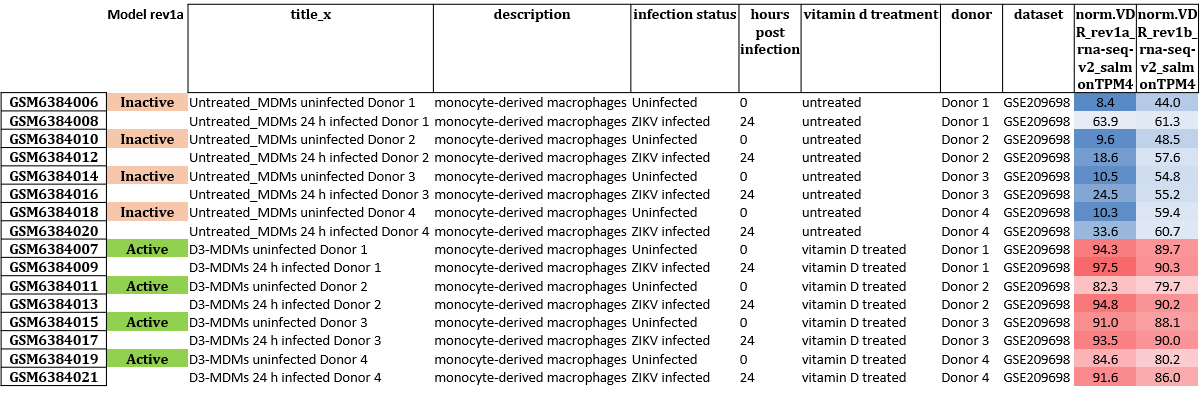

B

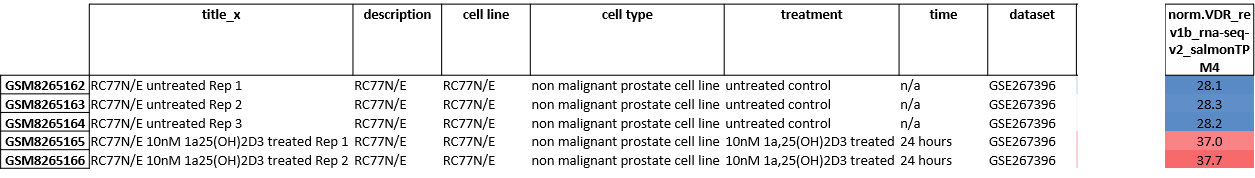

C.

*Figure 3. VDR models for Illumina high throughput RNAsequencing data. Calibration dataset GSE246309. B. Validation dataset GSE209698, macrophages, treated with Vitamin D. C. GSE267396. Prostate cells treated with vitamin D. For more detailed descriptions of the respective datasets, see text.*

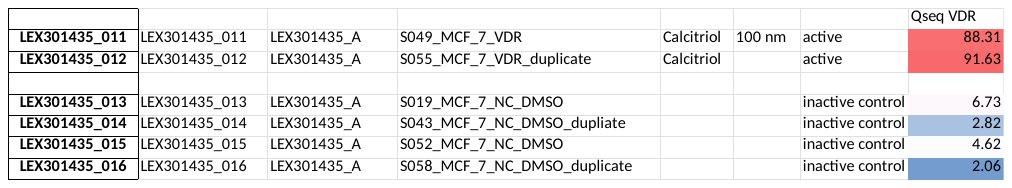

A

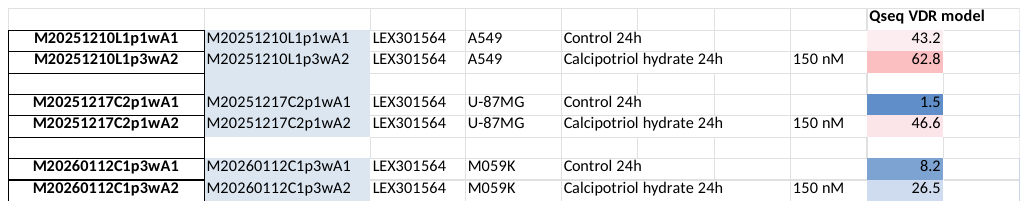

B.

*Figure 4. VDR (VDR-G) model for Quantseq RNA sequencing data.*

- *Calibration data. MCF-7 (breast cancer) cells were treated with a synthetic vitamin D analog, Calcitriol, for 24 hours, in a concentration of 100 nM to generate samples with a ‘ground truth’ active VDR STP.*

*Validation data. A549 (lung cancer), U87MG and M059K (glioblastoma) cells were treated with vitamin D analog Calcitriol for 24 hrs at a concentration of 150 nM.*

#### Development of a computational model for P53 activity.

The human P53 protein is considered the ‘guardian of the cell’. It consists of 393 amino acids, making up several domains: the N-terminal transactivation domain (TAD), the proline-rich domain (PRD), the central DNA-binding domain (DBD), the tetramerization domain (TD), and the C-terminal regulatory domain (CTD). It exists as monomer, dimer or tetramer, the latter specifically induced by cellular stress. Activity of the P53 transcription factor protein ^99^, encoded by the highly conserved p53 gene, is controlled by post-translational modifications, e.g. phosphorylation and many co-factor proteins, among which MDM2, which targets MDM2-bound p53 for degradation. In addition specific p53 gene mutations and SNPs influence activity of the P53 protein.

Activated P53 transcribes a specific set of target genes by binding to a p53-specific enhancer in the promoter region, consisting of two decameric repeats: RRRCWWGYYY (R, purine; W, A or T; and Y, pyrimidine). This results in increased amounts of mRNA’s of target genes, and increased concentrations of encoded proteins. These proteins ultimately exert the p53 function.

The P53 transcription factor plays an important role in cancer and is often deleted or mutated. It was originally discovered as an oncogene, while later it became apparent that wild-type (WT) p53 acts as tumor suppressor. Activated WT P53 induces such processes as cell-cycle arrest, apoptosis, senescence, and metabolism, and may inhibit the PI3K signaling pathway. P53 activity inhibits stemness and is associated with differentiation. WT P53 is important for innate immune function of monocytes ^19^,^23^. P53 has a well-established antiviral function, probably by inducing apoptosis of virus-infected cells. P53 function can be actively blocked by viruses^37^,^38^.

Binding between WT P53 and other transcription factors, such as the glucocorticoid receptor, in the cytoplasm has been documented, blocking nuclear transport and resulting in mutual functional inhibition^75^,^76^.

For the p53 transcription factor, a Bayesian network-based probabilistic computational model was generated that calculates P53 transcriptional activity inferred from mRNA levels of a defined set of high evidence target genes of the p53 transcription factor.

The resulting P53 activity score is presented on a normalized scale between 0 and 100 and quantitatively reflects STP activity. Necessary target gene mRNA levels can be measured by different methods, such as microarray, RNA sequencing, and qPCR^20^.

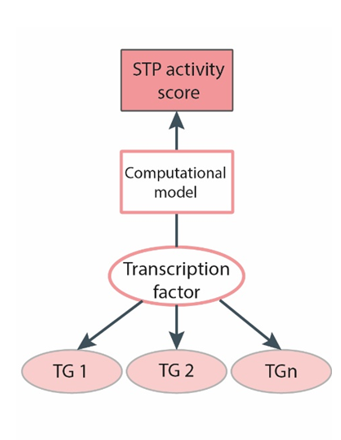

*Figure 1. Computational model for STPs and P53* ^14^*. Bayesian network-based probabilistic computational model calculates STP activity from mRNA levels of a defined set of high evidence target genes of the STP-associated transcription factor. STP or p53 activity score is on a normalized 0-100 scale.*

### Problems or disadvantages overcome by the invention

P53 activity is frequently abnormal in disease, in this patent evidence is shown for LC and other post-viral diseases, and for diseases associated with glucocorticoid resistance.

A method to measure P53 activity helps to identify mechanisms of disease and develop (companion) diagnostics, and treatments and tests to monitor treatment effects. Currently the only method used to as indication of a possibly active P53 is molecular staining, while P53 mRNA expression is used as a surrogate marker for P53 protein expression. Establishment that P53 protein is present in a sample is a necessary condition for an active P53. Lack of a better marker for P53 activity hinders investigations as to the role of P53 in physiology and especially a variety of diseases, including Long Covid. A means to quantitatively measure P53 activity can be used as a (companion) diagnostic method. Here, we present a method to infer the activity of p53. We employ the same mathematical modelling approach as applied in our previously filed patent applications, i.e. Bayesian network (“Assessment of cellular signaling pathway activity using probabilistic modeling of target gene expression” PCT/IB2012/053686, US 61/509137, EP11178148.0, and other patents). Alternatively, one can also use other algorithmic embodiments, for instance methods based on (pseudo-)linear combinations of the same target genes, as was exemplary shown to function properly as well (“Assessment of pathway activity using (pseudo-)linear combinations of target gene expression”, 61/745839).

### The main element(s) of the invention

The main element of this invention is the algorithm that encompasses a mathematical model that combines the expression of P53 target genes to infer the likelihood that the P53

A secondary element of this invention involves the lists of direct target genes that were found to be regulated by the p53 transcription factor, supported by experimental evidence.

Said mathematical model can be a probabilistic model such as a Bayesian network, as used in the presented results, or other mathematical techniques encompassing (pseudo-)linear combinations (see “Assessment of pathway activity using (pseudo-)linear combinations of target gene expression”). The generation of such Bayesian mathematical models has been described in detail in earlier patents and publications^14^.

### Detailed description of how to build and use the invention

*Selection of p53 direct target genes*

Table 1 contains the list of P53 target genes, that are transcribed upon binding of P53 to cellular DNA. These target genes are used in all P53 models, irrespective of the modality used to measure the mRNA levels as input for the model.

*Calibration and validation of P53 models for use on Quantseq mRNA data, high throughput Illumina RNAseq data, and Affymetrix expression microarray (Affy 133 2.0 plus) data*

The validated p53 models are applicable to multiple transcriptome/target gene measurement modalities, such as Affymetrix microarrays, RNAseq, Qauntseq-based 3’ prime end RNAseq.

P53 models are calibrated on a ‘ground truth’ dataset containing samples with known inactive P53 and activated P53, where activation is induced in a cell line using a P53-activating compound, such as nutlin or ATO. After calibration the P53 model is frozen.

Validation of the P53 models is performed by applying the P53 models to appropriate ‘ground truth’ datasets, with known P53 activity.

Calibration and validation Affymetrix and Illumina RNAseq datasets are from the public database GEO; Quantseq RNAseq data for calibration and validation are from DCDC-Tx.

Activity score of p53 is presented as log2 odds score or as a normalized activity score obtained by normalizing the log_2_(odds on:off) to values between 0 and 100. The normalized activity scale has the advantage of enabling comparison between Affymetrix-models based on target probesets (usually multiple probeset values per target gene) and RNAseq-models that use target gene counts as input, since the range of the log_2_(odds on:off) of a model is highly dependent on the number of input variables (which is higher in Affymetrix models because of the probeset-input).

b. *Calibration and validation of p53 models for Affymetrix H*[*uman Genome U133 Plus 2.0 Array data*](https://www.thermofisher.com/order/catalog/product/900466) *(Figure 2).*
   - Calibration dataset for p53 model: [GSE72359](https://www.ncbi.nlm.nih.gov/geo/query/acc.cgi?acc=GSE72359): MCF-7 cell line with TP53 silencing and Nutlin drug. Inactive: p53i (silencing) DMSO (n=3); Active: Vector Nutlin (n=3)
   - Model validation. Dataset GSE43596. Macrophages treated with vehicle (DMSO) or LPS or Nutlin.
   - Model validation. GSE26072. Rectal cancer treated with radiation, biopsy analysis before and after radiation. P53 activity is induced by radiation.
   - Model validation. GSE46493. U2OS cells treated with either Doxorubicin or Nutlin-3.

*Conclusion*: Affymetrix p53 model correctly infers p53 activity in blood- and epithelial cell types.

c. *Calibration and validation of p53 model for High throughput Illumina RNAsequencing data (Figure 3).*

- Calibration dataset: GSE214101. RNA-sequencing was performed on p53-inactivated human triple negative breat cancer cells to evaluate gene expression changes following MDM2 loss. Genes and pathways that are regulated by p53/p73 were induced with MDM2 loss.
- Validation datasets:
  - GSE145482. To gain more evidence of the potential to engage the p53 response pathway at the transcriptional level, HCT116 p53+/+ cells were treated with 1 µM MANIO or DMSO control for 24 hours
  - GSE183008. RNF187, a RING family ubiquitin ligase, facilitates breast cancer growth and inhibits apoptosis via modulating P53 signaling. RNF187 is elevated in breast cancer and correlates with breast cancer survival only in P53 wild type groups. The bio-informatics analysis shows that RNF187 negatively correlates P53 target gene expression, such as IGFBP3 and FAS in breast cancer. RNF187 depletion inhibits breast cancer growth and facilitates cell death. Breast cancer cell mRNA samples were summarized in six samples, divided into two groups, siControl and siRNF187.
  - GSE217068. [Lung adenocarcinoma cells with overexpressed p53-regulated tumor-suppressive lncRNA (PTSL)](https://www.ncbi.nlm.nih.gov/geo/query/acc.cgi?acc=GSE217068)
  - GSE227127. Diclofenac inhibits esophageal squamous cell carcinoma through suppression of metabolic pathways and activation of p53 signaling
    ESCC cell line TE11 treated with 200 µM of Diclofenac for 48 hours.
  - GSE261911. CD34 hematopoietic cells expressing either GFP or mutant p53 (p53R248W).

*Conclusion*: The Illumina RNAseq p53 pathway model correctly infers p53 activity.

d. *Calibration and validation of p53 model for Quantseq (3’end) RNAsequencing data (Figure 4).*

- Calibration dataset (proprietary) LEX301435. MCF-7 cells were treated for 16 hrs with arsenic trioxide (ATO). ATO induces apoptosis (increase BAX gene expression and decrease in BCL2 gene expression), mediated by activation of p53.
- Validation dataset (proprietary). LEX301598. Liver cells were treated with 3 concentrations of ATO for 24 hrs.

*Conclusion*: The Quantseq RNAseq p53 pathway model correctly infers p53 activity.

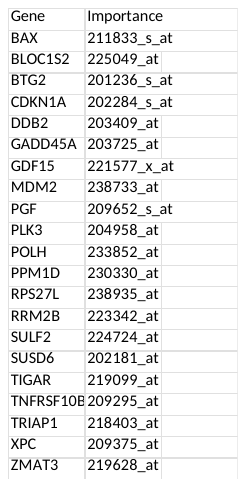

*Table 2. List with selected p53 target genes, used in the p53 models*

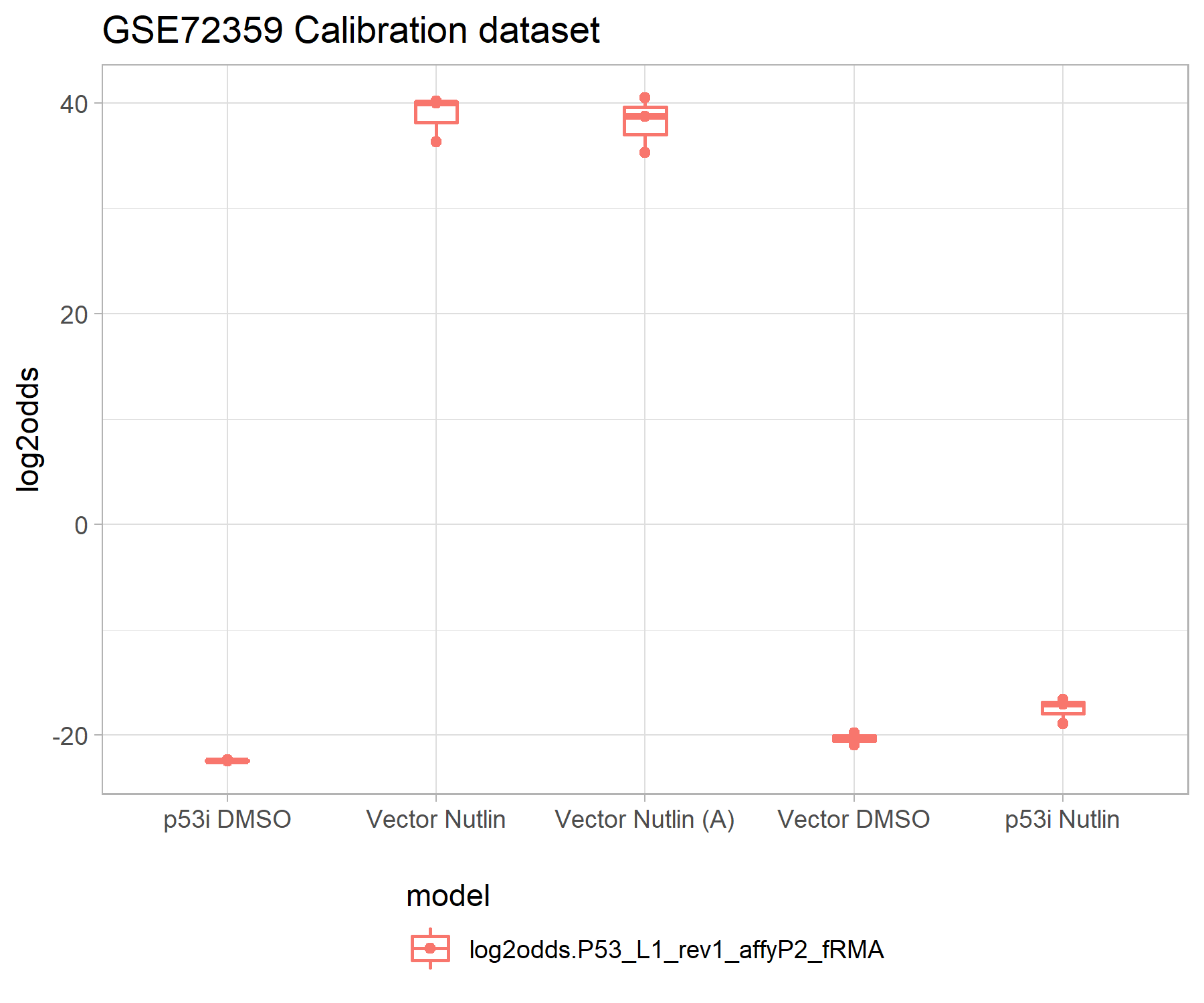

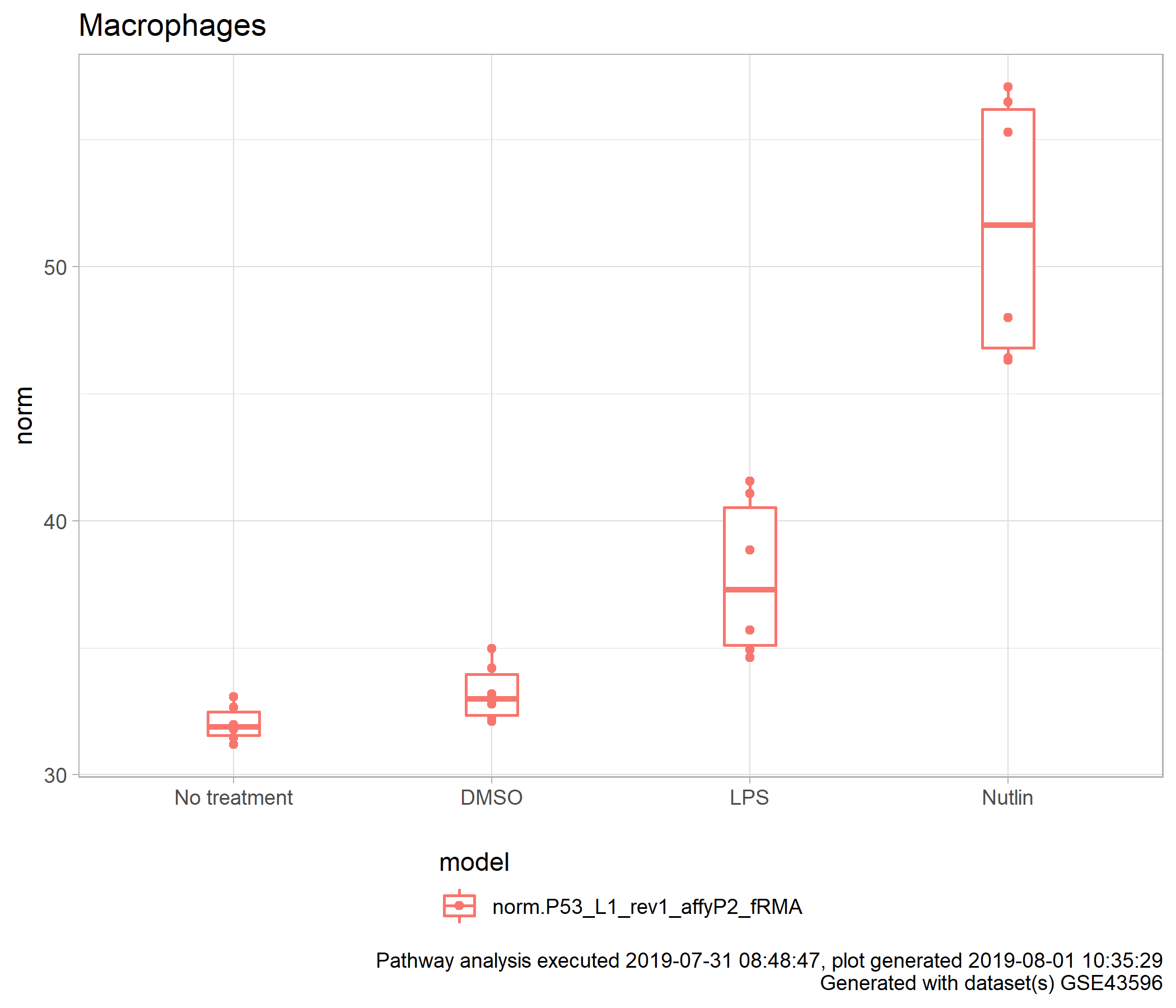

A	B

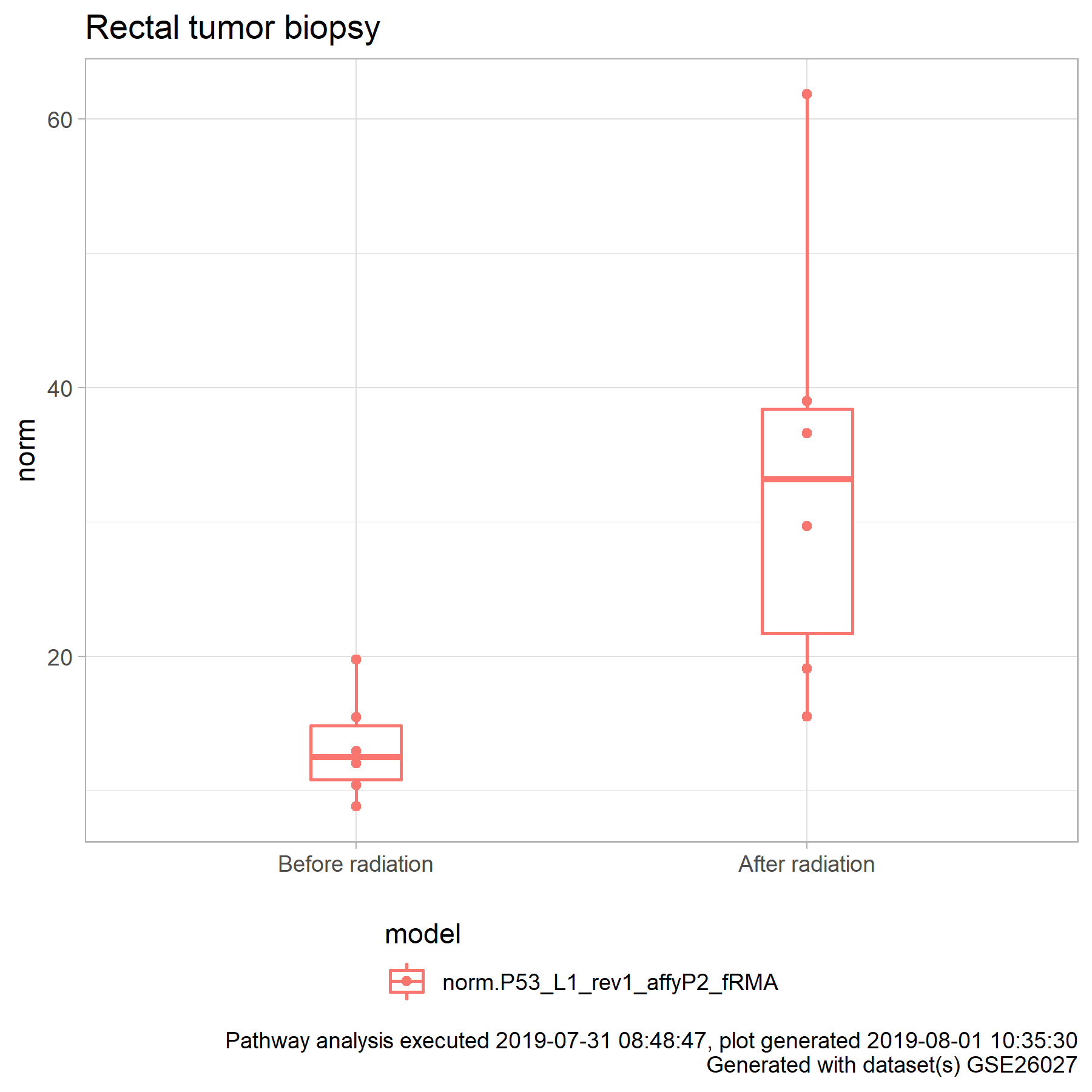

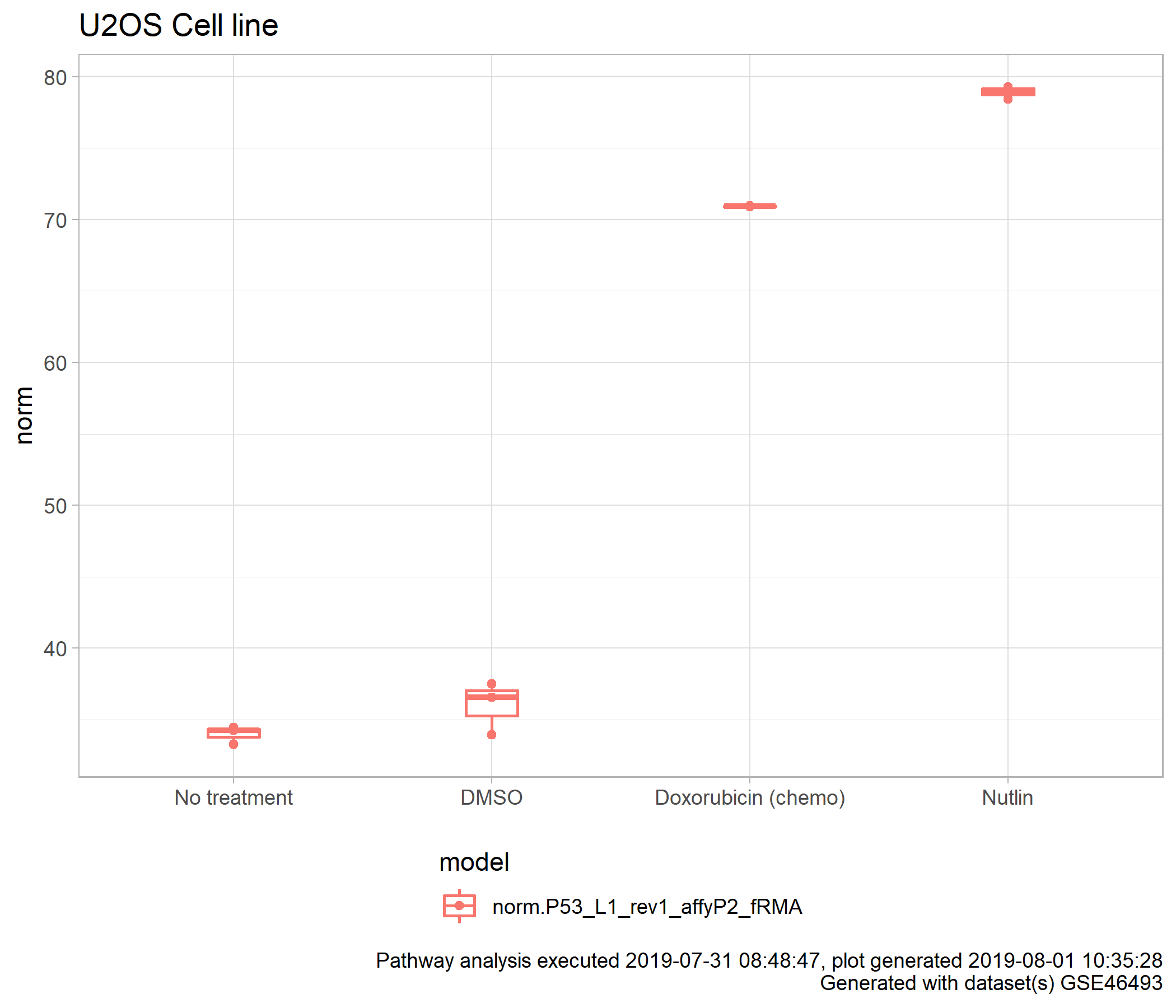

C	D

*Figure 2. p53 models for Affymetrix H[uman Genome U133 Plus 2.0 Array data.](https://www.thermofisher.com/order/catalog/product/900466)*

*Calibration and validation of the p53 model for use on transcriptome data from Human Genome U133 Plus 2.0 Arrays, generic use for epithelial cells and blood cells. STP scores (column 1,2,3) are presented on a normalized 0-100 scale on the y-axis*

E. *Model calibration. Dataset GSE72359. MCF-7 (epithelial) breast cancer cells, untreated control and nutlin-treated.*
F. *Model validation. Dataset GSE43596. Macrophages (blood cells) treated with vehicle (DMSO) or LPS or Nutlin.*
G. *Model validation. GSE26072. Rectal cancer (epithelial) treated with radiation, biopsy analysis before and after radiation. P53 activity is induced by radiation.*
H. *Model validation. GSE46493. U2OS (bone) cells treated with either Doxorubicin or Nutlin-3.*

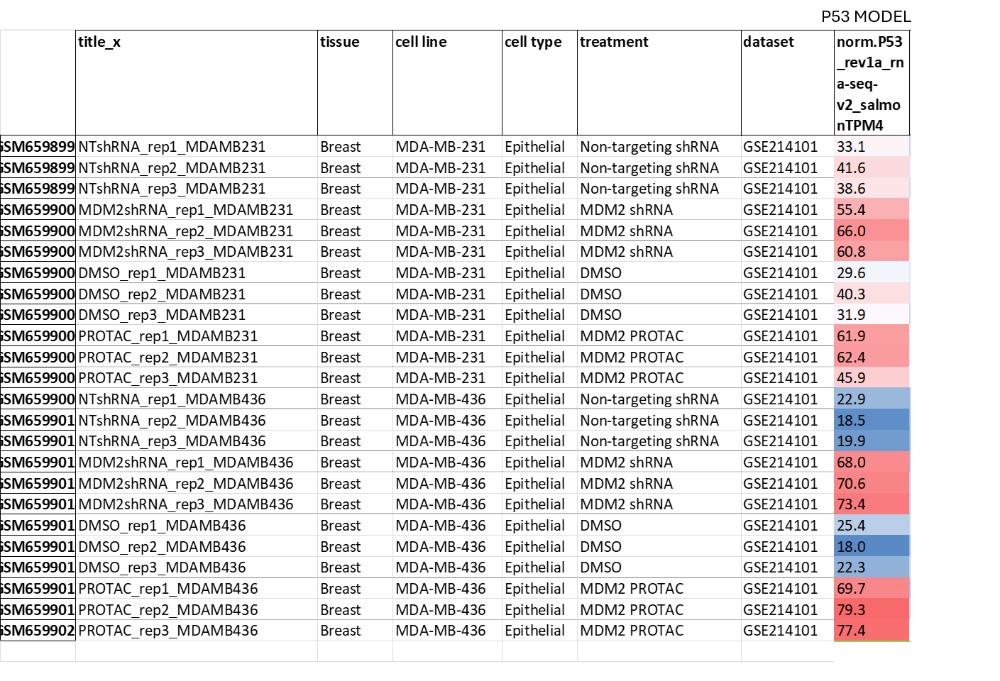

A

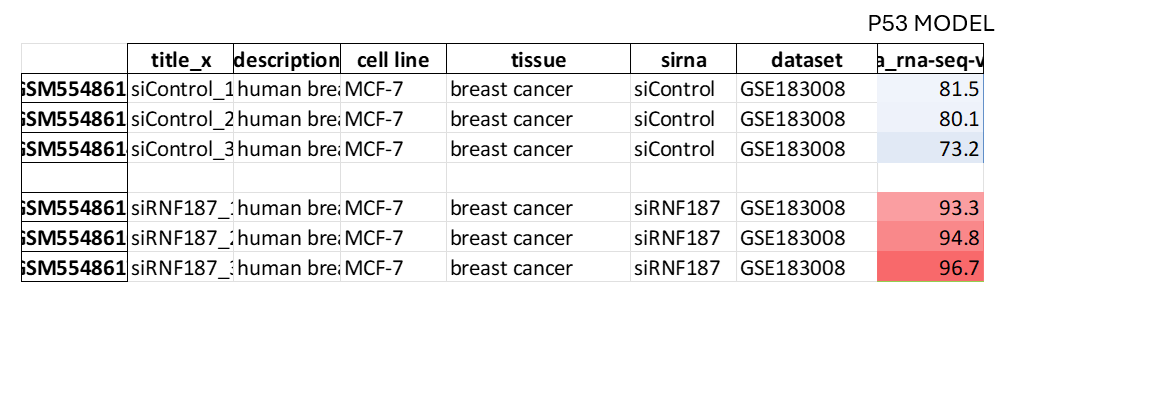

B

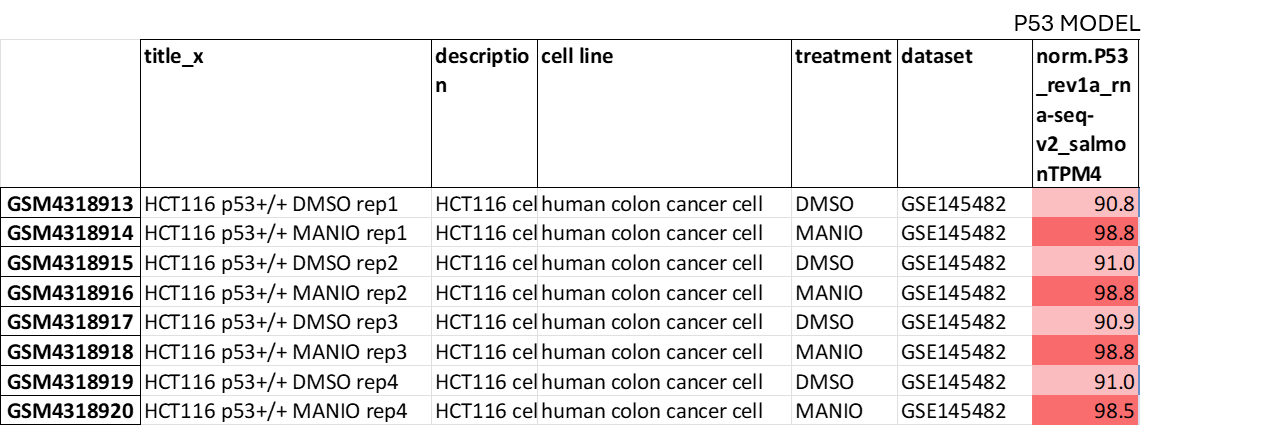

C

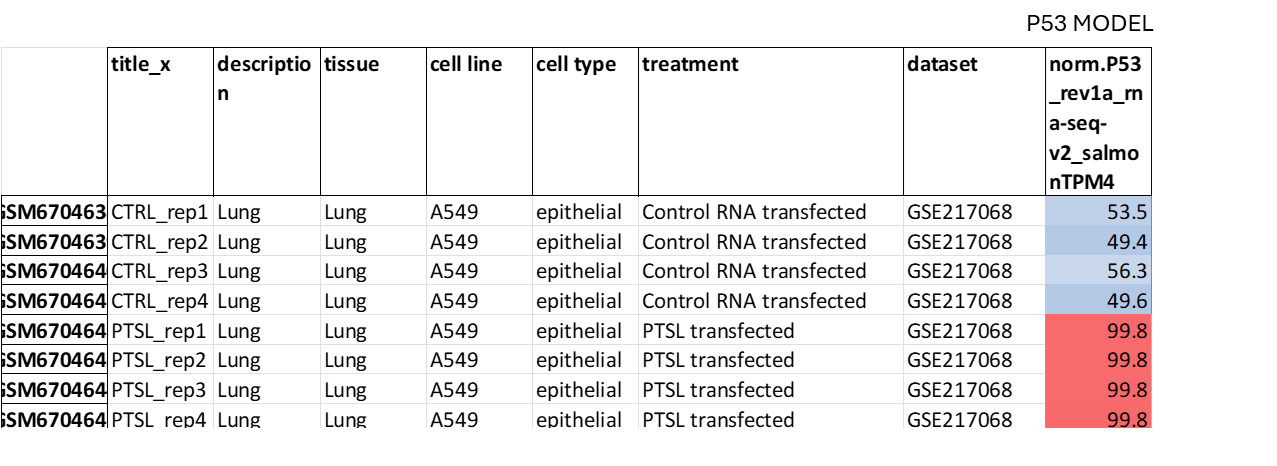

D

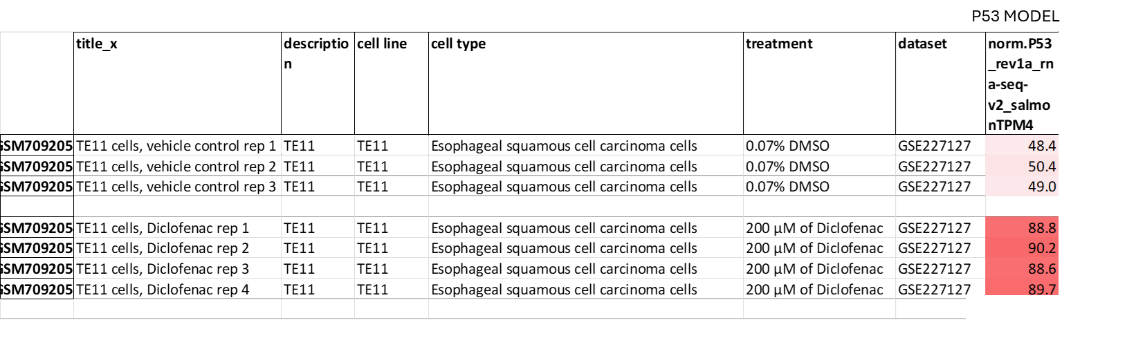

E

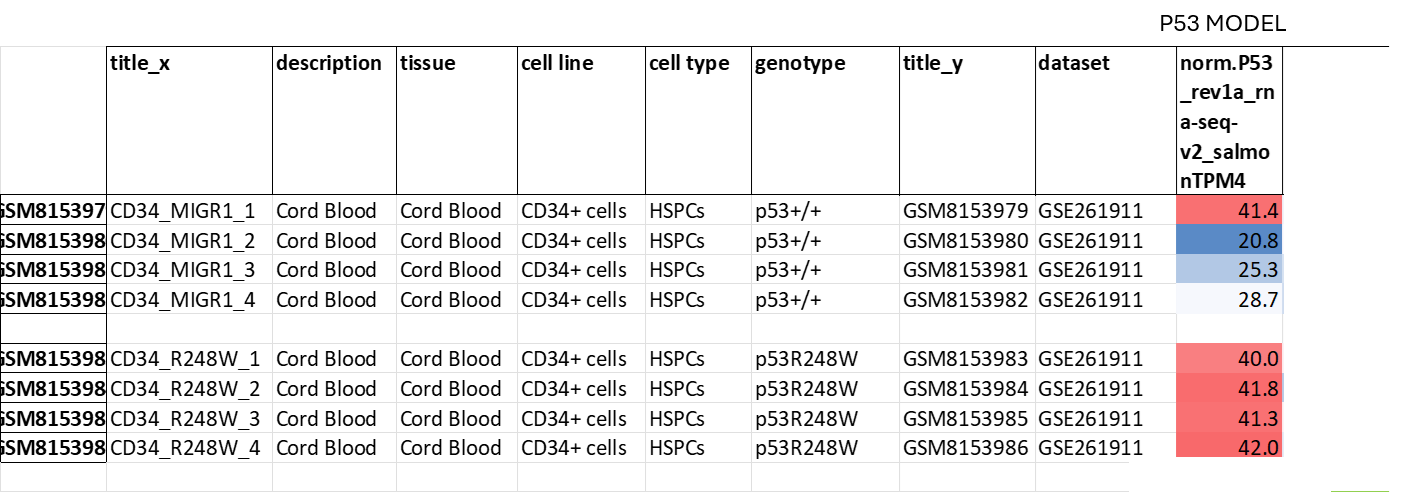

F

*Figure 3. p53 models for Illumina high throughput RNAsequencing data. A. Calibration dataset GSE214101. p53-inactivated human triple negative breast cancer cells treated with MDM2 shRNA to activate p53. B. Validation dataset GSE183008. Breast cancer cell mRNA samples divided into two groups, siControl and siRNF187 (increases p53 activity. C. Validation dataset GSE145482. HCT116 p53+/+ cells were treated with 1 µM MANIO, which increases p53 activity, or DMSO control for 24 hours. D. GSE217068. PTSL-transfected* [*to*](https://www.ncbi.nlm.nih.gov/geo/query/acc.cgi?acc=GSE217068) *activate p53. E. Validation dataset GSE227127. Esophagus carcinoma cells treated with Diclofenac to activate p53. F. Validation dataset GSE261911. CD34 hematopoietic cells expressing normal or gain-of-function mutant p53 (p53R248W), which hyperactivates p53. For more detailed descriptions of the respective datasets, see text.*

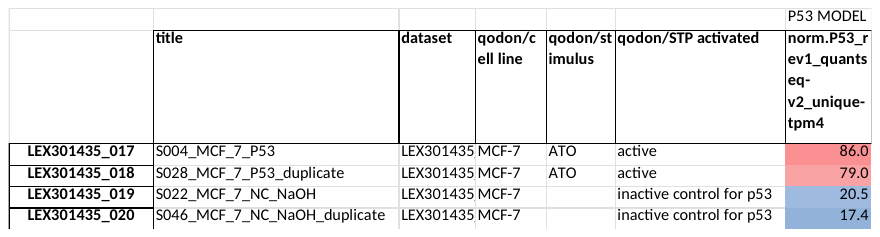

A1

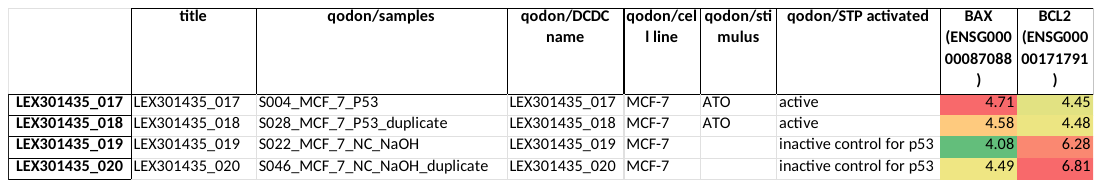

A2

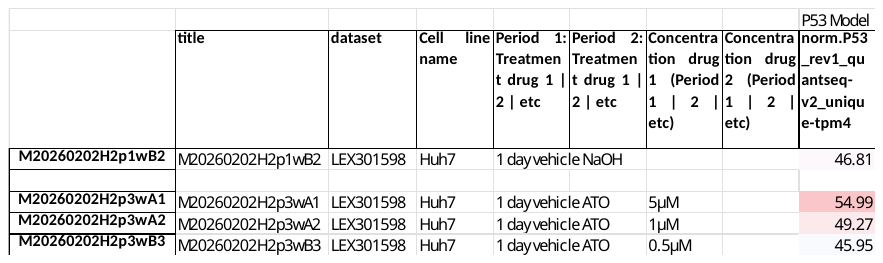

B1

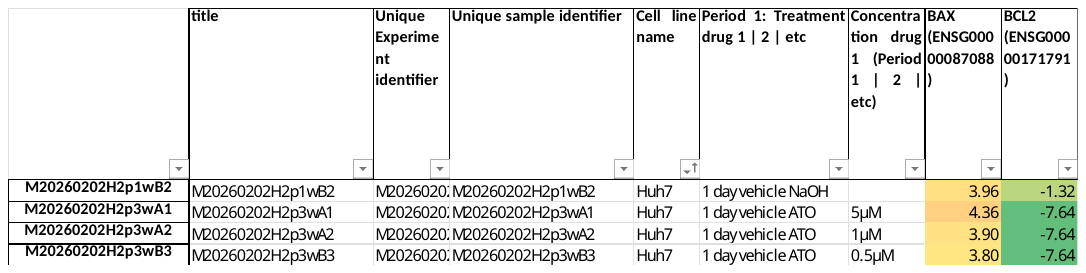

B2

*Figure 4. p53 model for Quantseq RNA sequencing data.*

*A1. p53 activity scores for calibration dataset (proprietary) LEX301435, MCF-7 cells were treated for 16 hrs with arsenic trioxide (ATO) or vehicle only.*

*B1. P53 activity scores for validation dataset (proprietary) LEX301598. Liver cells were treated with 3 concentrations of ATO or vehicle for 24 hrs.*

*A2, B2: ATO induces apoptosis, as shown by increase in BAX gene expression and decrease in BCL2 gene expression, which is mediated by activation of p53.*
